# Context-dependent and non-reciprocal responses of miR-1185-1-3p to its predicted targets accompanied by broad transcriptional alterations across gliomas and non-glioma cancer models

**DOI:** 10.64898/2026.12.12.773511

**Authors:** Yinghao Zhang, Jinhai Wang, Hua Yang, Xuhong Lin, Changjiang Qin, Pengpai Zhang

## Abstract

MicroRNAs are well-documented to repress target translation via 3′UTR interactions. Using a microRNA sponge, we preliminarily identified miR-1185-1-3p as a novel up-regulatory intermediate for PLK1 downregulation in U87 cells with VAMP5 knockdown plus NDRG4 overexpression, yet this effect was cell-line-dependent, as the sponge failed to reduce PLK1 in T98G. We thus validated the strategy’s generalizability across cancer lines and resolved factors underlying divergent responses. We confirmed that the miR-1185-1-3p sponge stably downregulates two direct 3′UTR-interacting oncogenic targets, PLK1 and LGALS8. This effect is partially generalizable — PLK1 suppression is widespread in glioma lines — but still shows context-dependence and independent of 3′UTR mutations. We identified a series of contextual determinants and validated two candidates: CHRDL1 potentiates sponge-induced PLK1 downregulation and achieves PLK1 suppression together with growth inhibition in T98G, while ZNF215 attenuates LGALS8 downregulation and even reverses trend to upregulation under sponge. The two factors may undergo crosstalk and act only in a permissive cellular background. Beyond these direct targets, the sponge triggers systemic anti-tumor changes by repressing canonical oncogenic signatures including hypoxia adaptation, EMT, glycolysis and cell-cycle-related E2F targets in multiple lines (gliomas, HeLa derivatives, HepG2, MDAMB231, SW837). In contrast, the strategy fails in HCC827 lung adenocarcinoma cells, where hypoxia-adaptive genes are transcriptionally downregulated but show elevated protein levels, reflecting resistance to hypoxia-signature suppression. Finally, we demonstrated robust non-reciprocal regulation: ectopic miR-1185-1-3p overexpression cannot upregulate PLK1 or LGALS8 even in native contexts sponge-induced downregulations are validated. These findings suggest the potential of miR-1185-1-3p sponge expression as a broadly applicable anti-tumor strategy, deepen our understanding of this microRNA, and yield valuable leads for future investigations.

**Graphic abstract:** 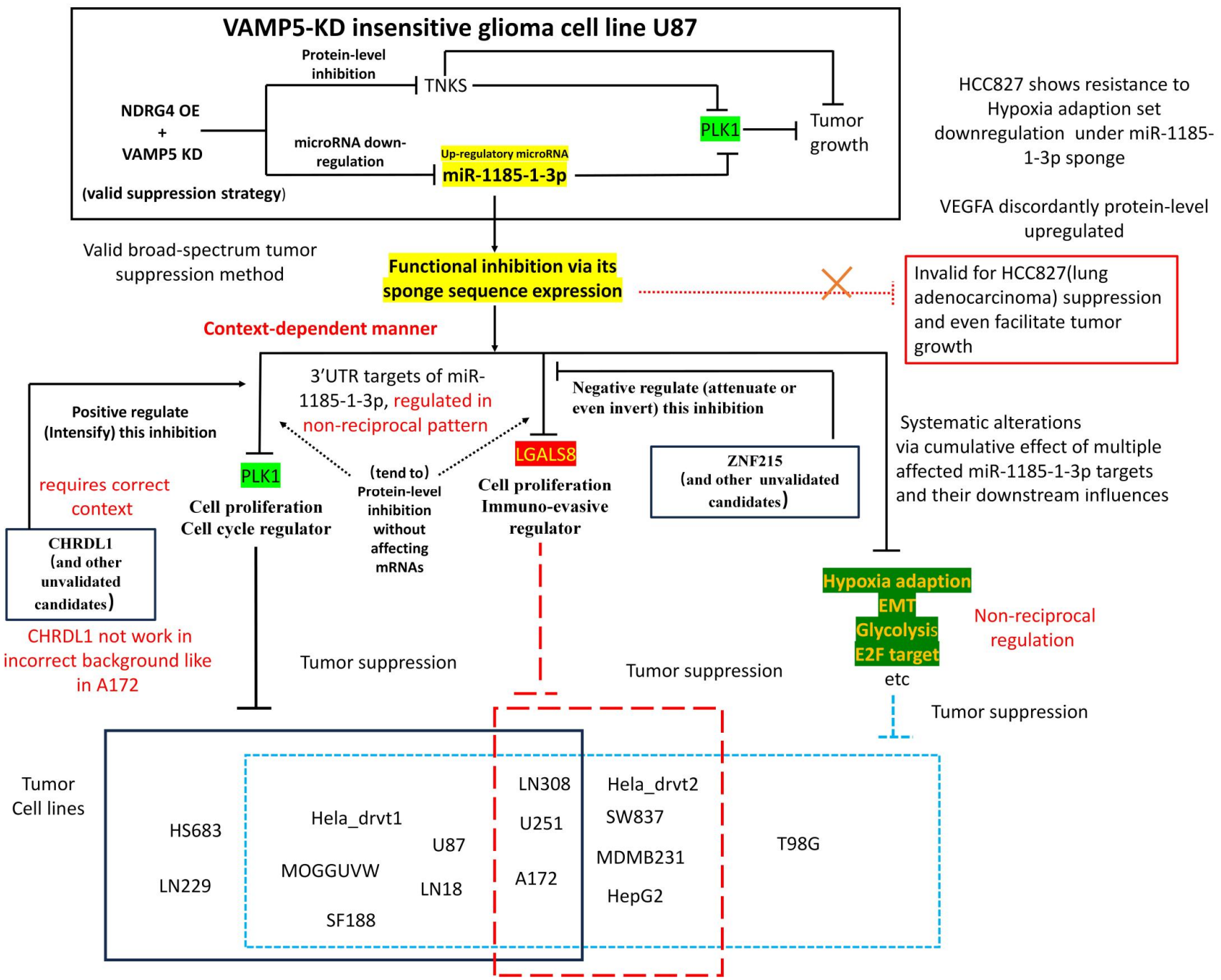

## Introduction

Glioma is the most common primary malignant tumor of the central nervous system, characterized by high invasiveness, strong heterogeneity, and poor prognosis, which poses a serious threat to human health and brings great challenges to clinical diagnosis and treatment. Despite the continuous advancement of comprehensive treatment strategies including surgery, radiotherapy, and chemotherapy, the therapeutic effect of glioma remains unsatisfactory, especially for high-grade gliomas such as glioblastoma, where the median overall survival of patients is still limited to only 12-15 months [1–3]. Therefore, exploring novel molecular regulatory mechanisms and identifying potential therapeutic targets are crucial for improving the prognosis of glioma patients.

MicroRNAs are a class of endogenous non-coding RNAs with a length of 18∼24 nucleotides, which play important regulatory roles in various physiological and pathological processes, including cell proliferation, apoptosis, invasion, and differentiation, by binding to the 3’ untranslated region (3′UTR) of target gene mRNAs to mediate post-transcriptional regulation, or confer global, cumulative regulations on a series of gene sets that is beyond a single 3′UTR interaction [4]. Dysregulation of microRNAs were discovered tightly related to the progression of tumors including gliomas. Overexpression of those tumor-suppressive microRNAs mimic, and downregulation, or inhibiting the 3′UTR binding activity of oncogenic microRNAs can suppress cancer [5]. For example, miR-124 overexpression in gliomas repress DNA repair related genes and impair Temozolomide resistance [6]; Overexpressing miR-451 in gliomas suppress epithelial-mesenchymal transition by inhibiting CAB39 [7]. Knock-out of miR-21 via CRISPR-CAS system reduce glioma growth and downregulate a series of its downstream targets [8]. Blocking miR-496 by overexpression of its sponging counterpart, long non-coding RNA HCG11 caused upregulation of miR-496’s target, CPEB3 that involved into ultimate growth suppression of gliomas [9]. Another strategy exploited overexpression of circle RNA Hsa_circ_0008225 to sponging-inhibit the function of miR-890 and upregulate its 3′UTR target ZMYND11 as effector for gliomas suppression [10, 11]. Overall, microRNAs are crucial targets for glioma therapy.

All the cases above follow a fundamental theory that microRNAs repress the expression of 3′ UTR targeting genes. However, if there exist up-regulatory effect of microRNAs to its 3′UTR targeting genes? This phenomenon was first observed true at 2007 on a luciferase reporter assay specifically under serum-depletion condition [12], but lacking published follow-up for periods until recent 6 years. Meanwhile, our previous study [13] identified several novel up-regulatory microRNAs as partial intermediates in VAMP KD or VAMP5 KD plus NDRG4 OE induced PLK1 downregulation and correlated growth suppression of gliomas. They are miR-1301-3p, miR-12135 and miR-1185-1-3p. But the validations via standalone inhibiting their 3′UTR binding abilities showed cell line specific, heterogeneous outcome on PLK1. Thus, it is essential to test the consistency of their PLK1 upregulating functions and if they are generalizable enough to serve as an independent therapeutic target across multiple glioma and non-glioma cancers. We chose miR-1185-1-3p as object in this study. Artificially designed microRNA sponging sequence targeting miR-1185-1-3p through mismatch-contained incomplete binding [14] was constructed into lentiviral inducible-expressing delivery system to remove possible viral toxicity. Viral particles were transfected into multiple glioma and non-glioma cells to test the suppression effectiveness/generalizability in vitro or in xenograft model, and influences on other 3′UTR targets or RNA-level systematical responses. We developed a QPCR based semi-quantification method to specifically test the open of sponge sequence expression. CCK8 cell viability assay, immune fluorescence assay, cell cycle test, TSA (Tyramide Signal Amplification) single or multiplex staining assay and bulk RNA-seq were used for experimental validation of tumor suppression effect. Based on these methods and further exploration of the new downstream clues, we gradually confirm the broad-spectrum roles of miR-1185-1-3p sponge anti-cancer strategy across multiple gliomas and several non-glioma cancers (including cervical cancer, breast cancer, hepatocellular carcinoma and rectum cancer) via at least one mechanism below: downregulation of miR-1185-1-3p direct 3UTR target, proliferation regulator, PLK1; downregulation of its another 3UTR target vital for immune-escape, LGALS8; and overall, systematic inhibition of a series of pro-tumorigenic processes like hypoxia adaption, EMT (Epithelial–Mesenchymal Transition), glycolysis, and E2F transcription factor-regulated targets related to cell cycle. We also confirmed the unique context-dependent manner and non-reciprocal regulation pattern of miR-1185-1-3p’s regulation on its direct 3UTR targets and indirect influences on downstream systematic alterations.

## Material and Method

### Cell lines and cell culture

The sources of glioma cell lines utilized, including LN18, U87, LN229, A172, MOGGUVW, HS683, LN308, U251, SF188, T98G were introduced previously[13]; Lung adenocarcinoma HCC827 (this origin recorded as HCC827_1), rectal adenocarcinoma SW837 and model cell line Hek293T were purchased from MeisenCTCC; Another origin of HCC827 (recorded as HCC827_2), breast cancer line MDA-MB231 (shown as MDMB231 in figures and manuscript) and hepatocellular carcinoma cell line HepG2 were purchased from Hunan Fenghui Biotechnology Co., Ltd; Derivative cells of cervical cancer Hela cell line, described as Hela_drvt1 and Hela_drvt2, respectively, were provided from an anonymous laboratory. All the cell lines above performed STR (short tandem repeat) identifications to verify their real status. These cells were cultured with DMEM (Dulbecco’s Modified Eagle Medium) high glucose medium containing 10% FBS (Fatal bovine serum, 11011-8611, Tianhang, Hangzhou, China) plus 1% penicillin–streptomycin under 37℃, 5% CO2 conditions in cell incubator and were tested free of mycoplasma contamination by PCR test or dapi staining.

### MicroRNA-seq

Part of the microRNA-seq data on U87 and T98G under VAMP5 KD (knock down) plus NDRG4 OE (overexpression) conditions belong to the supplementary files of our previous publication[13]. No new dataset was generated in this study.

### Lentiviral based microRNA inhibition method

Lentivirus (LV) expression or TET-ON system via inducible expression of miR-1185-1-3p sponge sequence were applied to inhibit the microRNA’s functions adequately and durably. LV sponge reagent was prepared following typical protocols. Briefly, 4-mers tandem of miR-1185-1-3p reverse complementary sequence meanwhile possessing mismatch bases was cloned into viral vector plasmids (puromycin resistance, no fluorescence) with CMV promoter (stable expression) or TRE3GS promoter (TET-ON inducible expression). Next, vector plasmid and package plasmid psPAX2, pMD2G were co-transfected into Hek293T cells, harvesting the supernatant at 48h and 72h after transfection, centrifugating first at 4℃, 2000g, 10mins to remove cell debris and second at 4℃, 82700g, 2h to concentrate LV particles via collecting precipitation and redissolving with medium. To construct stable TET-ON inducible miR-1185-1-3p cell lines, LV with MOI (multiplicity of infection) ranging from 10 to 60 (values depending on cell lines) was added into cell medium and preserved for 2 days, then screened with 5ug/ml puromycin for 5 days. To turn on the expression of miR-1185-1-3p sponge sequence in vitro or in vivo, doxycycline hydrochloride (Dox) was added to medium (with concentration 2-3 ug/ml), or mice feeding water (concentration 3mg/ml), respectively. The whole miR-1185-1-3p sponge sequence cloned into viral vector plasmid was recorded in supplementary table.

### Quantitative PCR testing miR-1185-1-3p sponge sequence

Quantitative PCR (QPCR) was used to identify the expression of miR-1185-1-3p sequence via semi-quantitative way. Details were shown in fig 1f and fig 2a. Testing primer pair covers the sponge sequence-plasmid backbone junctions to assure the binding specificity. For stable expressed sponge sequence detection, the forward primer is CCTGAATCTAGGTCGACAATCATAA, reverse primer is GTTGATTGTTCCAGACGCGTATAT; For inducible expressed sponge sequence detection, the forward primer is: CCCTCGTAAAGAATTCATAAGAGTC, the reverse primer is: AGGTGGTCTGGATCCATATACAG; Human β-actin (ACTB) and α-tubulin (TUBA1A) was utilized as housekeeping gene; β-actin: forward: TAGTTGCGTTACACCCTTTCTTG; reverse: TCACCTTCACCGTTCCAGTTT; α-tubulin: forward: CTTCCACCCTGAGCAACT. Reverse: TCCAACACGAGGTCAATGA. Briefly, after 3 days of Dox induction to TET-ON stable sponge cell lines, total RNAs were harvested via Trizol reagent (by removing old medium, adding Trizol to lysate cells and collecting the mixtures) and extracted through phenol-chloroform-isopropanol method to acquire purified mRNAs dissolved in RNase free ddH2O; The cDNA was synthesized via HiScript III RT SuperMix for qPCR (R323-01, Vazyme, Nanjing, China) and performed as manufacture’s protocol: 4×gDNA wiper mix (4μL)+purified model RNA (1pg-1μg), adding ddH2O to 16μL, reaction for 2mins at 42℃, then adding 5 × HiScript III qRT SuperMix (4μL), reacting on PCR at 37℃ for 15mins, 85℃, 5s to get first strand of cDNA for next step. The 20 μL reaction system for QPCR: 2×QPCR SYBER GREEN Mix 10μL + Forward primer (0.4μL) + Reverse primer (0.4 μL) + cDNA template (2 μL) + RNase free ddH2O (7.2μL). The amplification conditions as follow: initial denature at 95℃ for 5mins; annealing and extension: 44 cycles; 95℃ 10s, 60℃ 30s in each cycle.

**Fig 1:**
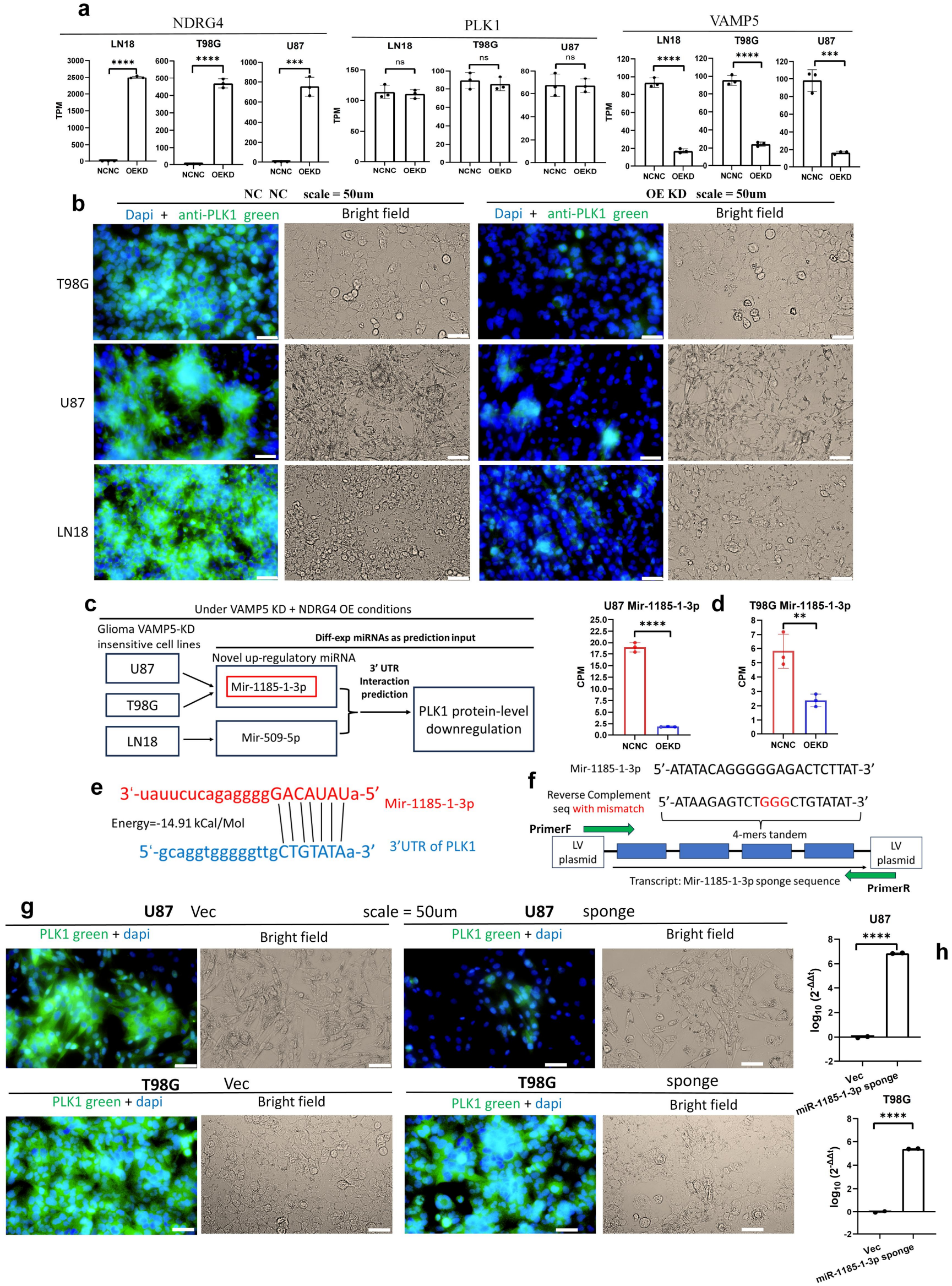
MiR-1185-1-3p, a novel up-regulatory microRNA originally discovered as an intermediate for PLK1 protein level downregulation under NDRG4 OE plus VAMP5 KD (OEKD) conditions on glioma cell lines U87 and T98G, behave heterogeneous outcome when it was experimentally validated standalone; a: RNA-seq results showing no significant change on PLK1 under OEKD condition of glioma cell lines; NCNC means transfection with Negative Control shRNA virus plus Negative Control of OE virus (empty vector) b: IF (immune fluorescence results staining PLK1 on these 3 cell lines demonstrated its protein level down-regulation; this mRNA-protein inconsistency indicates the function of microRNAs; c: Workflow of PLK1-targeting microRNAs identification on 3 glioma cell lines, in which miR-1185-1-3p was main focus of this study; d: barplots of miR-1185-1-3p on its original identification of U87 and T98G cells; e: 3′UTR binding prediction of miR-1185-1-3p with PLK1 mRNA; f: design of miR-1185-1-3p sponge lentivirus; g: experimental validation on U87 and T98G using miR-1185-1-3p sponge lentivirus shows heterogeneity on influence to PLK1 expression; h: QPCR result indicating the expression of sponge sequence inhibiting miR-1185-1-3p

**Fig 2:**
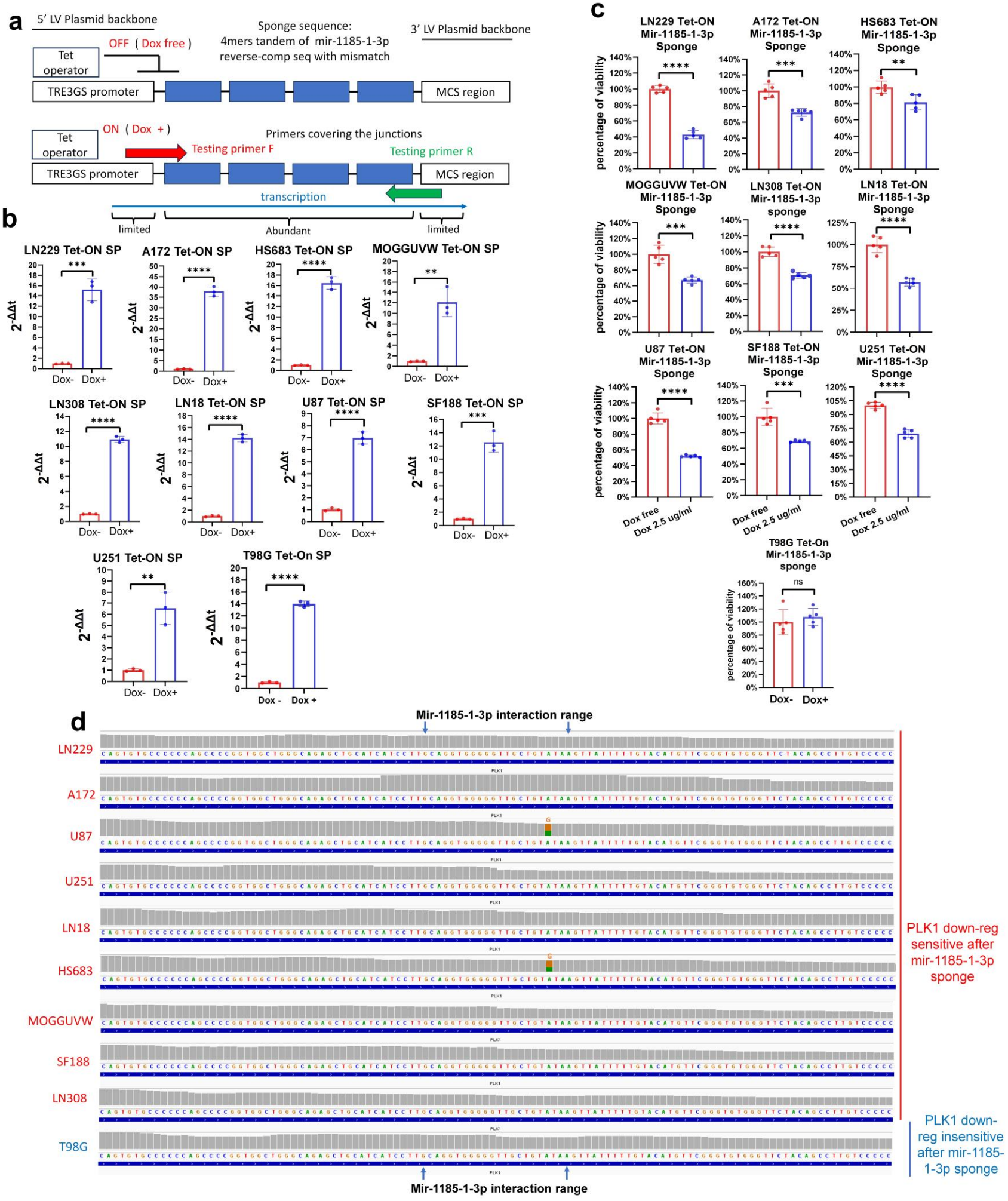
Using TET-ON inducible sponge lentivirus system, inhibition of miR-1185-1-3p is demonstrated to be an wide-spectrum solution to suppress the growth of most glioma cell lines except T98G in vitro; a: Design of TET-ON miR-1185-1-3p sponge lentivirus system and the testing primer pair of sponge sequence; b: QPCR testing results proving the inducible expression of sponge sequence on TET-on stable cell lines; c: In vitro cell line viabilities results indicating the growth suppression of miR-1185-1-3p sponge on 9 different glioma cell lines but no significant effect on viability of cell line T98G; d: IGV visualization results of RNA-seq read coverage across the PLK1 3UTR locus showing miR-1185-1-3p interaction range in related glioma cell lines; Compared to reference human genome sequence, there is no total sequence base mutation within or near the miR-1185-1-3p binding area.

### Cell viability test

CCK8 method was applied to test in-vitro cell viabilities. The TET-ON inducible sponge stable cell lines with 2.5ug/ml or without Dox addition were cultured for 3 days in 24-well plate, then old medium was replaced with 1% CCK8-adding medium. CCK8-adding medium in cell-free well was blank samples. The reaction proceeded avoiding light in 37℃, 5% CO2 incubator for 75mins, then 200ul medium from cell-containing wells or blank well of 24-well plate was added into 96-well to test the OD450 on microplate-reader. Cell viability= 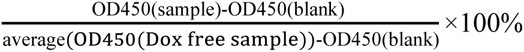.

### Immune fluorescence staining and semi-quantification

After 3 days of induction with Dox, cells cultured in 24-well plate were immobilized with 4% formaldehyde for 15mins, washed with PBS 3 times, permeabilized with 0.2% TritonX-100 for 10 mins, washed with PBS 3 times, blocked with 50 mg/mL BSA (Bovine serum albumin) plus 10% goat serum (SL038, Solarbio, Beijing, China) blocking buffer for 1h, then incubated with primary antibodies (rabbit originated anti-PLK1, ab189139, Abcam, UK, 1:300 dilution rate; Mouse originated anti-PLK1, ab17056, Abcam, UK, 1:100 dilution; rabbit originated anti-LGALS8, GB111657, ServiceBio, Wuhan, China, 1:300 dilution; All diluted with blocking buffer) at 4℃ overnight; The primary antibody was removed the next day. Then Cells were washed 3 times, adding goat-anti-rabbit 488 secondary antibody (ab150077, abcam, UK) or goat-anti-mouse-594 secondary antibody (ab150120, abcam, UK) with 1:500 dilution via blocking buffer and incubated for 30mins, washed 3 times after secondary antibody removal, stained with 10 μg/ml dapi for 2 mins, washed 1 time and finally ready for taking photos under Olympus fluorescent microscopy. When recording pictures under fluorescence filed, identical exposure time and background removal were controlled between control and test samples of same cell line under same condition. To semi-quantify the protein-level expression of PLK1, ImageJ software was used to measure the fluorescence level (recorded as intDensity) and dapi count (on 20× magnificent rate via plugin cell counter) or dapi positive area (on 10×or 4×magnificent rate via basic imageJ measurement) of the whole pictures. Relative signal intensity=intDensity/dapi count or intDensity/dapi area. Two or three non-overlapping pictures were analyzed and one or two representative sights of each cell line under corresponding condition were exhibited in figures.

### Animal experiment

10 tumor cell lines that are tumorigenic in immune-suppressive nude mice were used for experiment, including U87, LN18, U251, LN308, Hela_drvt1, Hela_drvt2, MDAMB231, HepG2, SW837 and HCC827_2. At least 5×10^6 cells were trypsin-digested, resuspended with DMEM and mixed with same volume of matrixgel (G4130, ServiceBio, Wuhan, China). The mixtures were subcutaneously injected into the left flank of the 6-week female nude mice. To inhibit miR1185-1-3p by sponge sequence expression, the Dox was added into feeding water at concentration of 3mg/ml at day 3 since injection and was replaced with new-prepared solution every 4 days. The mice were subjected to euthanasia at day 16, next tumor spheres were resected, immobilized with 4% Paraformaldehyde for 48h. For cell line LN308-planted mice, endpoint was earlier at day 12 in case of the total disappearance of the Dox+ tumor sphere. Tumor sizes and weight were recorded, then they were made into paraffin-embedded sections that are ready for following TSA staining.

### TSA single or double staining

TSA (tyramide signal amplification) single staining method was applied for specific visualization of interested proteins on xenograft model acquired tumor sphere sections. Brief protocol are as follow: First, deparaffination through soaking sections into xylene (10 mins × 3 times), and hydrogen via gradient immersion of 100%, 95%, 70%, 50% ethanol, ddH20 sequentially (each for 10 mins), finally wash twice with ddH2O; Then sections were transformed into 1×tris-EDTA retrieval reagent (G1207, ServiceBio, Wuhan, China) and heated with water bath at 100℃ for 15mins, cooled naturally to room temperature and wash with PBS; Next circling staining region with hydrophobic pen and covering with 3% H2O2 (4℃, 30mins, avoiding light), washed sections 3 times and blocked with 30mg/ml BSA for 30mins at 4 ℃; Primary antibodies including anti-PLK1 (1:1000, 208G4, CST, MA, USA), LGALS8 (1:1000, GB111657, ServiceBio, Wuhan, China), VEGFA (1:500, GB15165, ServiceBio), NDRG1 (1:300, GB111959, ServiceBio), CA9 (1:2000, GB153899, ServiceBio), CXCR4 (1:1000, Ab181020, Abcam, UK), SNAI2 (1:3000, GB115172, ServiceBio), HK1 (1:2000, GB150134, ServiceBio), SLC2A1 (1:10000, GB153496, ServiceBio), HMGA1 (1:3000, GB113561, ServiceBio), HMGB2 (1:2000, GB113839, ServiceBio), HIF1A (1:500, GB151339, ServiceBio) were incubated on sections overnight at 4℃ (all diluted with blocking BSA buffer); For single staining method, after removal of primary antibodies and 3-times washing with PBS, the HRP-linked secondary antibody (GB23303, ServiceBio Wuhan, China) were added on staining region for 1h, avoiding light, then washed 3 times using PBS; IF488-linked or IF594-linked tyramide reagent (G1231, G1242, ServiceBio, Wuhan, China) diluted at 1:500 (1×TBST with 0.003%H2O2) was incubated on sections in dark, room temperature for 10 mins; After removal of tyramide reagent, samples were washed with TBST 3 times, stained with dapi and mounted with anti-quencher reagent (G1221, ServiceBio, Wuhan, China) that are ready for taking pictures with fluorescence microscope. For double staining, after the protocol described above incubated sequentially with first primary antibody, HRP-conjugated secondary antibody and marked with IF488-linked tyramide, repeat the operations from BSA blocking step, PBS washing, re-incubated with additional primary antibody, HRP linked secondary antibody and re-marked the samples with IF594-linked tyramide, TBST washing and finally stained nucleus with dapi and mounted using anti-quencher reagent. Same exposure time and background removal were performed between control and test sample sections of one cell line during imaging process on Olympus fluorescence microscope.

### Cell cycle test and analysis

TET-ON miR-1185-1-3p sponge stable cell lines were seeded with same cell count in 10cm plate for 1days, then cultured with (3 μg/ml) or without Dox for 4 days and trypsin-digested at endpoint. The cell suspensions were dispersed with 40μm strainer, centrifugated at 800rpm to dismiss supernatant and resuspend with 300μL PBS. Then the re-suspension were gradually added into 700μL cold ethanol and stored at -20℃ for more than 48h to immobilize cells. The cell cycle testing kit (C1052, Beyotime, Shanghai, China) were applied for staining immobilized cells with PI that protocols following the manual of the productor, and flowcytometry was the platform testing cell cycle. R package flowCore was used to read FCS files, gating according to FSC and SSC and static cell counts; ggplot2 was used to visualize cell cycle result through histogram, in which limit of Y axis, interval of X axis and binwidth between Dox free and Dox positive samples of same cell line were all controlled identical.

### RNA-seq and data analysis

Cells were lysed by Trizol and total RNAs were extracted by phenol-chloroform-isopropanol method. For xenograft tumor sphere samples, RNA was extracted using Trizol under frozen condition. Briefly, tumor tissues were quick-frozen in liquid nitrogen (frozen for 5mins) within 1h after dissection and stored at -80℃; Frozen samples were ground to fine powder in liquid-nitrogen, homogenization in Trizol reagent and total RNAs were purified with typical phenol-chloroform-isopropanol method. Then TruSeq RNA Sample Preparation Kit (Illumina, San Diego, CA, USA) was utilized to construct mRNA library and illumina Novaseq 6000 platform was applied for RNA sequencing. For data analysis, ensemble human genome annotation (version 108) served as reference annotation; Hisat2, samtools, stringtie workflow was utilized as quantification pipeline of mRNA expression; R package DESeq2 used for diff-exp analysis via negative binomial statical test (Padjust<0.01 set as threshold); Package clusterProfiler was used for GSEA (gene set enrichment analysis) based on diff-exp genes of DESeq2 analyzing result, in which Hallmark gene set from MsigDb (Molecular Signature Database) was the gene set library searched, and package ggplot2 was used to visualize the enrichment result in barplot form; Enrichment sets with Padjust < 0.05 were prioritized for presentation; If no such sets were available, sets with Pvalue < 0.05 were shown instead. Package rtracklayer was the extraction tool of TPM (transcript per million) values from GTF files that create to store the computation results of stringtie. Software IGV (Integrative Genome Viewer) was used to visualize the real sequencing coverage result of 3′UTR region of PLK1 and LGALS8, respectively, in which reference sequences exhibited below the coverage bars and mutated bases marked above the bars.

### Proteomics data

Part of our previously tested DIA (Data-Independent Acquisition) proteomics data on cell line LN18 and U87 subjected to miR-1185-1-3p stable sponge LV infection (that are the supplementary files of our previous publication[13]) were displayed in fig 8a. No new DIA proteomics data was generated in this study.

### Interaction prediction between miR-1185-1-3p and 3′UTR

Reference human genome sequence GRCH38 and ensemble human reference genome annotation (version 108) were applied to extract all the 3′UTR sequences through software bedtools with the assistance of R software and R package rtracklayer. Then software miRanda applied to calculate the binding energy between microRNA and 3′UTR, with threshold set energy<1 kcal/Mol as candidates.

### Identification of marker genes discriminating miR-1185-1-3p up-regulatory ability via 3′UTR interaction

Based on the experimental validation results, cell lines were divided into up-regulatory positive samples and negative samples (that means if inhibition of miR-1185-1-3p via sponge sequence downregulates its 3′UTR interaction genes). Next, R package DESeq2 was used to find the diff-exp genes, or context determinative factors reflecting this different phenotype. Results were exhibited in increasing order of adjust P values. RNA-seq samples used for identification were marked in supplementary file 1 with yellow background.

### Overexpression of genes or microRNAs

Overexpression of 2 identified marker genes above, CHRDL1 and ZNF215 to validate their determinative functions on 3UTR targets, and another overexpression of miR-1185-1-3p or negative control microRNA (NC miRNA, overexpression sequence is the mature sequence of MCE product: https://www.medchemexpress.cn/microrna-mimic-negative-control.html) are all performed through lentiviral transfections. Sequences cloned into vector plasmids were listed in supplementary table.

### QPCR test of microRNAs

Stem-loop method was used for microRNA QPCR test on cell lines overexpressing miR-1185-1-3p or NC miRNA. Trizol was used for cell line samples lysis, then Trelief ® Universal miRNA Extraction Kit (TSINGKE, TSR4001-50, Beijing, China) was used to purify total low-molecular-weight RNAs (<200 nucleotide) as manufacture’s instruction that was ready for next step. Stem-loop method specific primerRT (retro-transcription primer) sequence of miR-1185-1-3p is: GTCGTATCGACTGCAGGGTCCGAGGTATTCGCAGTCGATACGACATAAGA; PrimerRT sequence of NC miRNA is: GTCGTATCGACTGCAGGGTCCGAGGTATTCGCAGTCGATACGACCAGTAC; SynScript ® Ⅲ One-Tube RT SuperMix (+gDNA Remover) kit (TSINGKE, DLR102, Beijing, China) was used for first strand of stem-loop cDNA or U6 cDNA synthesis as conditions below: Total microRNAs template (2μL) + primerRT (1μL) + 4×SynScript ® Ⅲ one-tube RT SuperMix (5μL) + RNase free ddH2O (adding to 20μL); After thorough mixing, the system were reacted on PCR following the conditions 37℃, 2mins, 55℃, 10mins and 92℃, 5s to acquire cDNA that stored on ice for next step.

Most samples used sybergreen dye method to test QPCR: primerF testing miR-1185-1-3p: CGGCATATACAGGGGGAGAC; primerF testing NC miRNA: CGCGGCTTTGTACTACACAAAA; Common primerR testing these 2 microRNAs: ACTGCAGGGTCCGAGGTATT; PrimerF of human housekeeping gene U6 is: CTCGCTTCGGCAGCACA, primerR of U6 is: AACGCTTCACGAATTTGCGT. ArtiCan^CEO^ SYBR qPCR Mix (TSINGKE, DLQ101, Beijing, China) used in sybergreen based QPCR reactions, with conditions as follows: ArtiCan^CEO^ SYBR qPCR Mix (10μL) + primerF (10μM, 0.8μL) + primerR (10μM, 0.8μL) + cDNA template (1μL) + RNase free ddH2O (7.4μL); QPCR reaction parameters: Initial denature: 95℃, 5mins; Cycling stage: 95℃, 15s, 60℃, 20s, 72℃, 20s, 40 cycles of this process.

For cell line Hek293T testing miR-1185-1-3p that sybergreen method failed to acquire satisfactory result, Taqman probes were applied for QPCR test. MicroRNA purification and 1st strand cDNA synthesis conditions were same as introductions above. 2×T5 Fast qPCR Mix (Probe) kit (TSINGKE, TSE301, Beijing, China) was used for Taqman probe based QPCR test with reaction system: 2×T5 Fast qPCR Mix (probe) (10μL) + primerF (10μM, 0.7μL) + primerR (10μM, 0.7μL) + probe (10μM, 0.6μL) + cDNA template (1μL) + RNase free ddH2O (adding up to 20μL); Reaction conditions: Denature stage: 95℃, 2mins; Cycling stage: 95℃, 15s, 60℃, 30s; 40 cycles of this process. To test miR-1185-1-3p, primerF is GCGCATATACAGGGGGAGAC, primerR is ACTGCAGGGTCCGAGGTATTC, probe is 5’-FAM-CAGTCGATACGACATAAG-MGB-3’; Testing housekeeping U6, primerF is CGCTTCGGCAGCACATATAC, primerR is GCTTCACGAATTTGCGTGTC, probe is 5’-FAM-TGGAACGATACAGAGAAGATTAGCATGGC-BHQ1-3’.

2^-ΔΔt^ value was used for relative quantification of QPCR results. Calculation details can be found in supplementary file 6.

### Data visualization and static

Except stated methods above, software Prism Graphpad (version 10.12) was used for plot of data and two-tailed student test (t-test) was the static analysis tool in this study.

### Data availability

Readcount list of all RNA-seq samples was exhibited in supplementary file 1; Compete GSEA results of corresponding cell lines searching against MsigDb Hallmark collection were documented in supplementary file 2; Complete lists regarding marker genes (contextual determinants) indicating PLK1 and LGALS8 down-reg sensitivity under miR-1185-1-3p sponge were recorded in supplementary file 3 and supplementary file 4, respectively; Supplementary file 5 documented interaction calculation result between miR-1185-1-3p and 3′UTR regions of all protein-coding transcripts (annotated by Ensemble human genome annotation version 108). Raw data of QPCR, semi-quantification of immune fluorescence and cell viabilities tests were listed in supplementary file 6. Raw data files can be obtained from corresponding author by providing reasonable request.

## Result

### Up-regulatory miR-1185-1-3p showed heterogeneity on PLK1 regulation in different cell lines

Our published discovery indicated that VAMP5 KD plus NDRG4 OE (OEKD) in NDRG4-low exp gliomas that are insensitive to single VAMP5 KD could significantly suppress cell growth via downregulating PLK1 protein but not affecting its mRNA abundance [13], the parallel results shown as fig 1a and 1b. This symbolic mRNA-protein inconsistency implies the role of microRNAs’ intermediation during this process [15, 16]. By microRNA-seq analysis depicted as fig 1c, miR-509-5p and miR-1185-1-3p were identified as the mediators targeting PLK1 in their corresponding cell lines. Compared to classical inhibitory roles of miR-509-5p on PLK1 [17, 18], the notable expression trend of miR-1185-1-3p and its interaction with 3 UTR of PLK1 (fig 3d-e), indicating its novel up-regulatory role, arouse our interest. Using lentivirus-based stable expression of miR-1185-1-3p sponge sequence to validate its function independently, we observed heterogeneous outcome targeting PLK1 on original located cells U87 and T98G, respectively (fig 3f-g). Considering PLK1’s indispensable role to tumor growth and survival (fig S1), the contradictory trends of PLK1 alteration after miR-1185-1-3p inhibition demonstrates its context-dependent behavior on PLK1 upregulation and tumor suppression. Therefore, it is necessary to explore if this microRNA is a wide-spectrum tumor inhibiting targets in other tumor cell lines.

**Fig 3:**
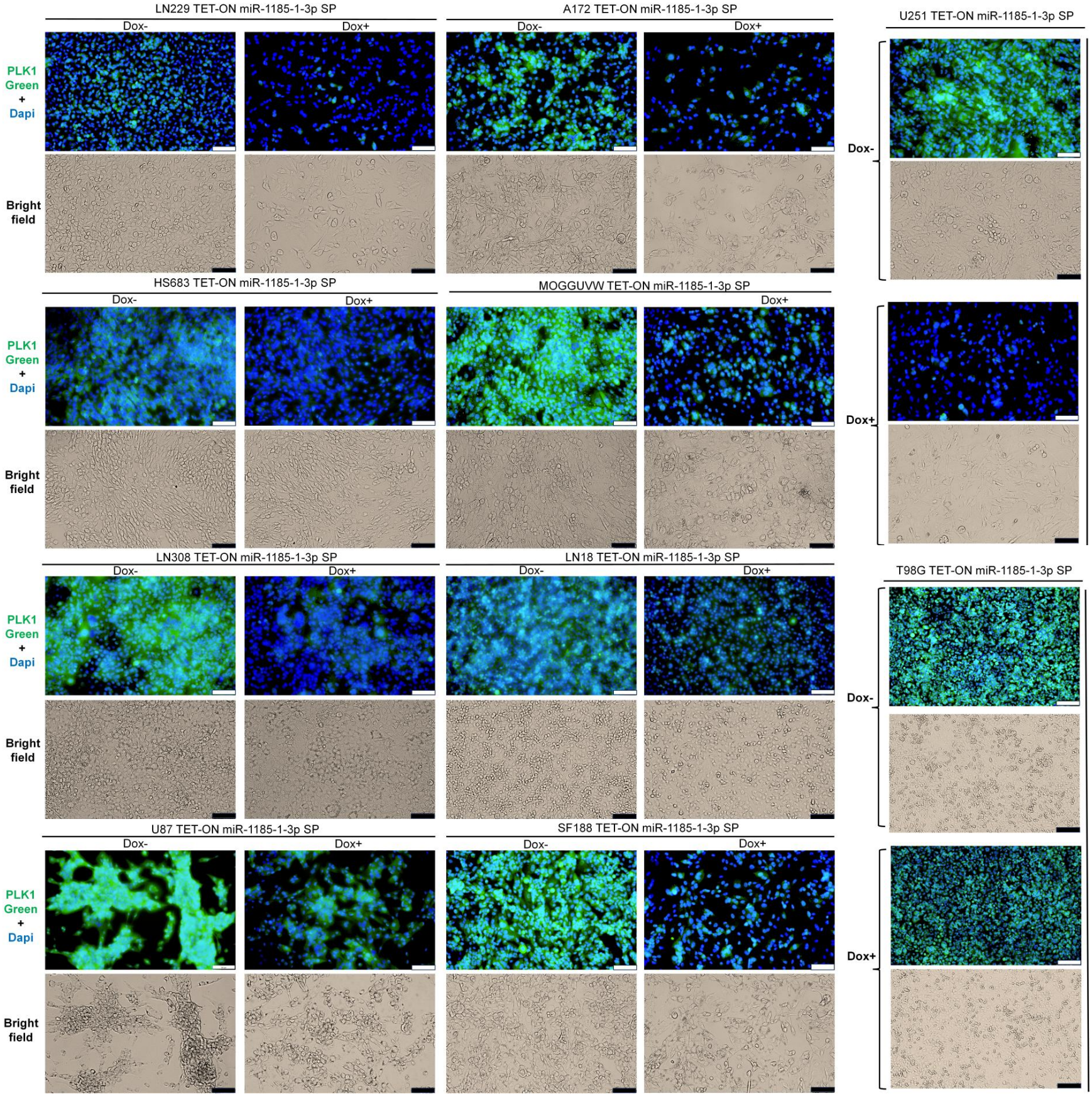
IF single staining PLK1 results on 10 different glioma cell lines that miR-1185-1-3p sponge sequence was inducible expressed demonstrates the up-regulatory effect of this microRNA to its PLK1 target and in-vitro, wide-spectrum effectiveness of miR-1185-1-3p inhibition strategy for PLK1-down-regulation-induced gliomas suppression (but invalid on cell line T98G); Scales in T98G stand for 200μm, the rest scales stand for 100μm

### MiR-1185-1-3p inhibition is a wide-spectrum strategy for growth and PLK1 suppression in most glioma cell lines

Instead of stable sponge sequence expression, we tried inducible expression system on U87 and another 9 glioma cell lines in all to test the effectiveness and generalizability of this microRNA inhibition strategy meanwhile excluding the possible intervention from lentiviral vector toxicity. Semi-quantitative test design of sponge sequence expression was described as fig 2a through quantitative PCR, while the testing result as fig 2b and cell viabilities of 10 cell lines in fig 2c. These results demonstrate that miR-1185-1-3p inhibition is a stable method for growth inhibition across most tested gliomas (9 of 10) but cannot affected cell line T98G. Fig 2d visualized the RNA-seq coverage of PLK1 3 ′ UTR region, indicating this distinction of viabilities response is not due to 3UTR sequence mutation. Further test of influence on PLK1 expression was exhibited in fig 3, in which PLK1 expression and cell densities were both apparently downregulated except T98G. Results from these 2 figures verified both the wide-spectrum supporting roles of miR-1185-1-3p via targeting PLK1 and the unique cell line specific property (or context -dependent manner) of this regulation axis that invalid in T98G.

### MiR-1185-1-3p inhibition behaved heterogeneous effect on PLK1 expression and cell growth in non-glioma cancer cell lines

We also tried the effect of this strategy on lung adenocarcinoma cell line HCC827, rectum adenocarcinoma cell line SW837, 2 derivative cell lines originating from common ancestor, cervical cancer Hela cell (described as Hela_drvt1 and Hela_drvt2, respectively), breast cancer line MDAMB231 and hepatocellular carcinoma cell line HepG2. The PLK1 IF staining results, cell viability results, QPCR semi-quantitative sponge sequence testing and RNA-seq coverage visualization of PLK1 3UTR results were shown in fig 4. Assuring adequate sponge sequence expression (fig 4a), the outcome of miR-1185-1-3p inhibition behaved considerable heterogeneity compared to the perfect consistency of PLK1 downregulation in 9 glioma lines: same effect only proved true in cell line Hela_drvt1, while in SW837 and Hela_drvt2 showed inversely PLK1 upregulation trend and no apparent influence of abundance on HCC827, HepG2 and MDMB231. However, cell viabilities suppression among these 6 non-gliomas displayed better generalizability compared to PLK1’s trend: including the expected Hela_drvt1, HepG2 and MDMB231 that PLK1 are non-responsive also showed significant cell viability inhibition, indicating the tumor suppression mechanisms beyond the single 3′UTR regulation axis of PLK1. Fig 4d demonstrated this heterogeneous effect on PLK1 abundance was not correlated with PLK1 3′UTR sequence mutation——though high rate of sequence mutation existing indeed. Results in fig 4b, 4d combining fig 2d and fig 3 implied the context factors determining the response of PLK1 downregulation after sponge seq expression in these tumor cell lines.

**Fig 4:**
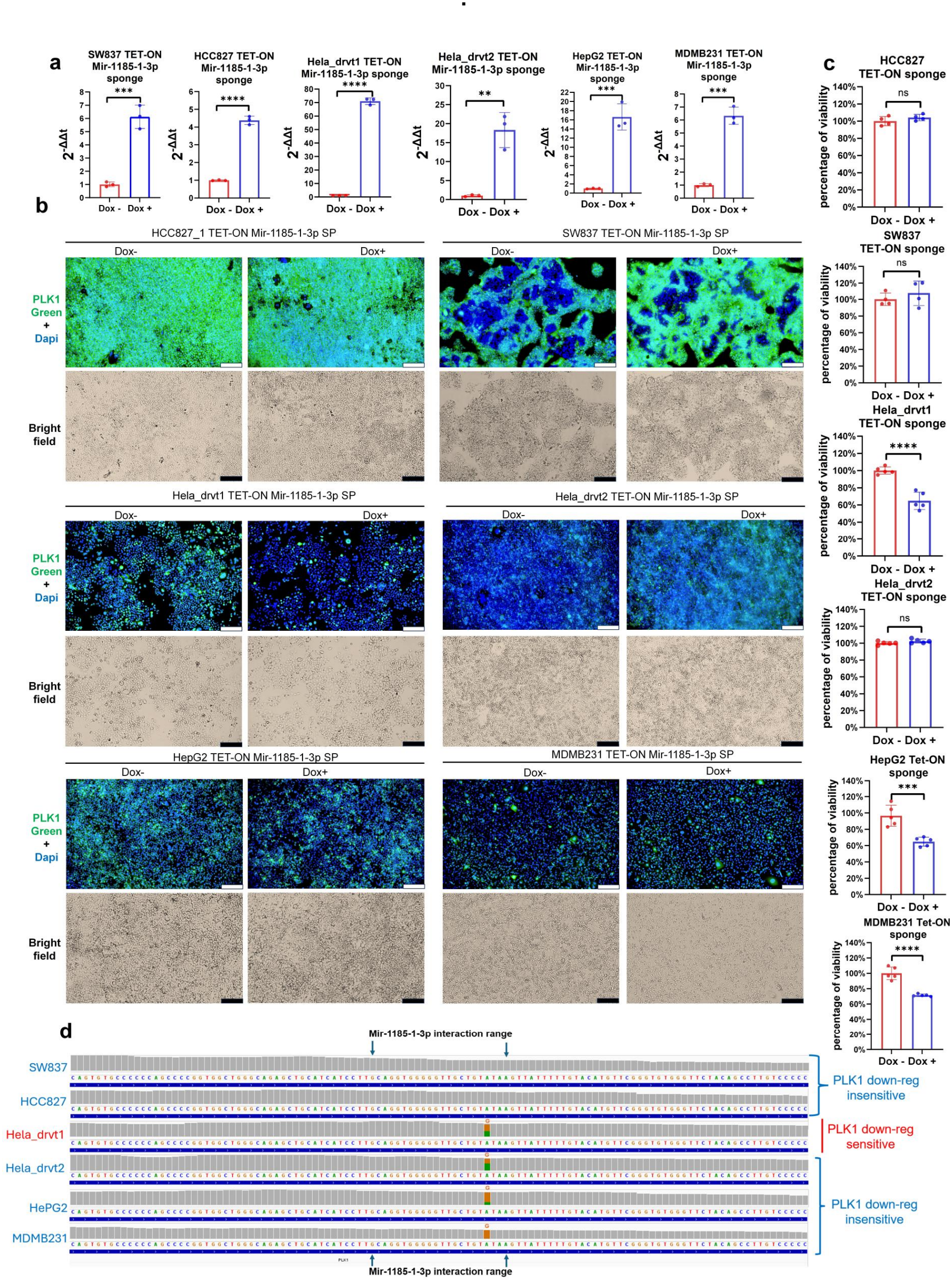
Inducible miR-1185-1-3p sponge results on another 6 non-glioma tumor cell lines, in which Hela_drvt1 is a non-glioma cancer cell line sensitive to miR-1185-1-3p-inhibition mediated PLK1 downregulation and meanwhile suggested the PLK1-independent suppression pathways; a: QPCR results testing inducible expression of sponge sequence on 6 non-glioma cell lines; b: IF staining PLK1 on 6 non-glioma cell lines; Scales stand for 200μm; c: cell viability results of 6 non-glioma cell lines under sponge condition. d: IGV visualization results of RNA-seq read marking PLK1 3UTR and miR-1185-1-3p interaction range across 6 non-glioma cell lines; PLK1 down-reg sensitivity is unrelated to 3UTR sequence variation in corresponding cell lines.

### Influence on cell cycle of miR-1185-1-3p inhibited gliomas and Hela cells

Due to the downregulation of PLK1 on gliomas and Hela_drvt1 cell under miR-1185-1-3p inhibited condition, we tested its effect on cell cycle, with Hela_drvt2, which PLK1 are not down-regulated, as a control team. Results shown as fig 5 including 8 cell lines in all. In 5 of them, glioma lines MOGGUVW, LN18, HS683, SF188, and Hela_drvt1 that PLK1 was downregulated under sponge condition, cell cycle results showed trend of G1 phase retention (reduce of G2/M, S phases and increase of G1 phase) via either peaks shape or cell count comparations. While in Hela_drvt2 that not behaving PLK1 downregulation, although the whole shape of the peaks were compressed, no significant G1 phase evaluation was observed either through peak shape or cell counts. Some atypical outcome on cell cycle influence were also observed on cell line U87 and U251, indicating a cell line specific, context dependent manner of miR-1185-1-3p-inhibition induced PLK1 downregulation caused downstream effect reflecting potent heterogeneity of glioma lines. Especially for U87 cell line which miR-1185-1-3p was originally identified as one intermediate of OEKD process (fig 1), cell cycle alteration behaved same trend between 2 conditions, demonstrating the reliability of its intermediating role in U87.

**Fig 5:**
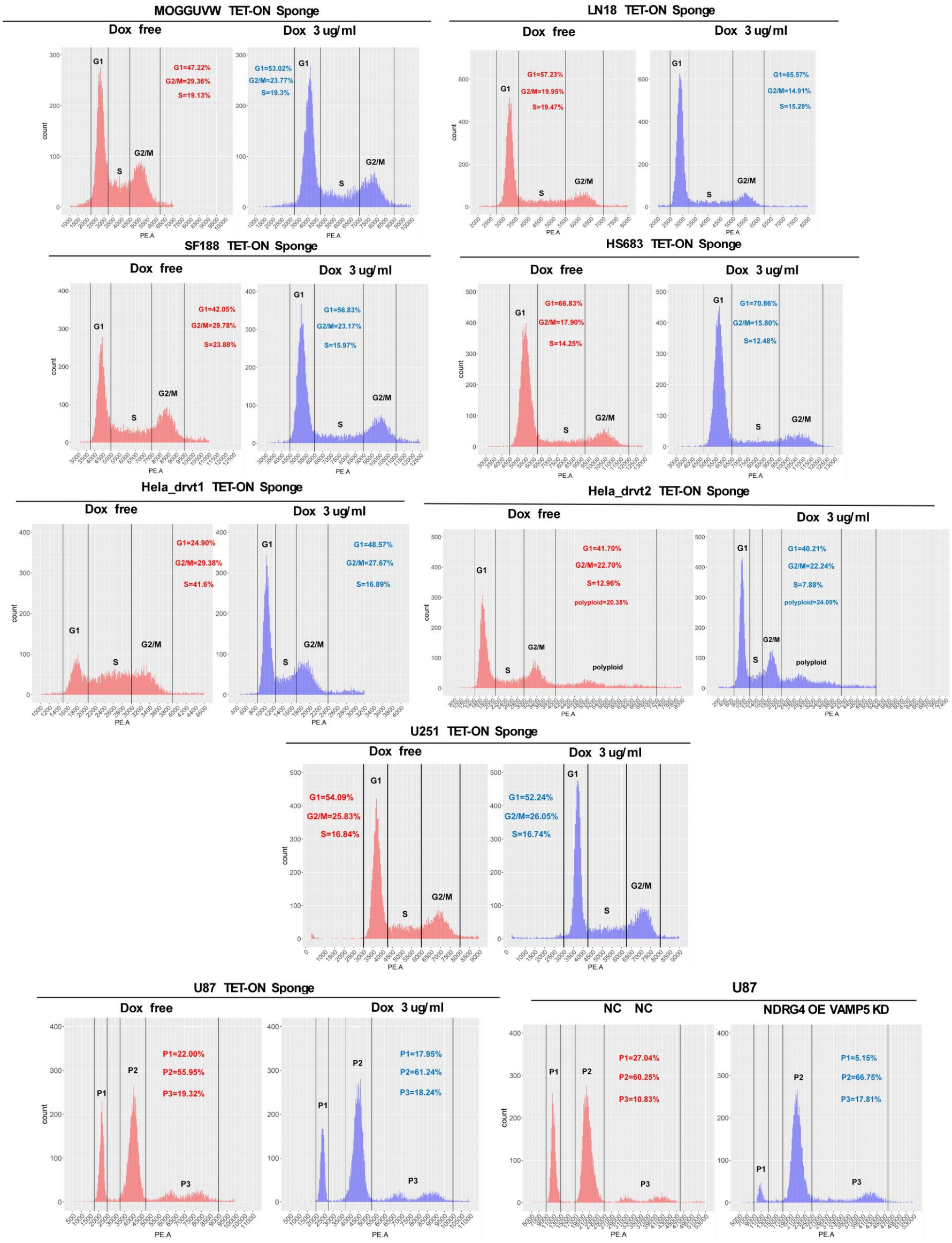
Cell cycle test results of 6 glioma cell lines and 2 Hela derivative lines under miR-1185-1-3p sponge sequence expression condition; Hela_drvt2 was set as a negative control sample that PLK1 not downregulated; In the PLK1 down-reg positive lines, 5 of all 7 displayed elevated G1 or suppressed G2/M but also existed exception cases in U251 and especially in the miR-1185-1-3p original identified cell line U87, in which the cell cycle trend is consistent with the original imposed VAMP5 KD plus NDRG4 OE condition; Bin width of histograms between control and test sample of each cell line under corresponding conditions was set equal.

### MiR-1185-1-3p inhibition is effective for gliomas and Hela cells inhibition in vivo causing disturbance of PLK1

The xenograft testing result in-vivo shown as fig 6 illustrates the sole consistent suppressing trend of tumor growth in vivo, albeit less significant on cell line LN18 (fig 6a), and the general downregulation of PLK1 (fig 6b). What is unexpected is the displaying results of cell line Hela_drvt2 that behaved contradictory trend of tumor growth compared to in-vitro result in fig 4. Although its total PLK1 expression did not decrease in vitro and was not apparently exhibited as downregulating pattern compared to another 5 in-vivo testing cell lines, its PLK1 showed obviously abnormal distribution. This phenomenon of in-vivo Hela_drvt2 suppression implies again additional effects of miR-1185-1-3p inhibition on tumor growth that are out of the scope of PLK1 targeting via 3′UTR, meanwhile indicating the outcome of same condition between invitro and in xenograft model can be distinct.

**Fig 6:**
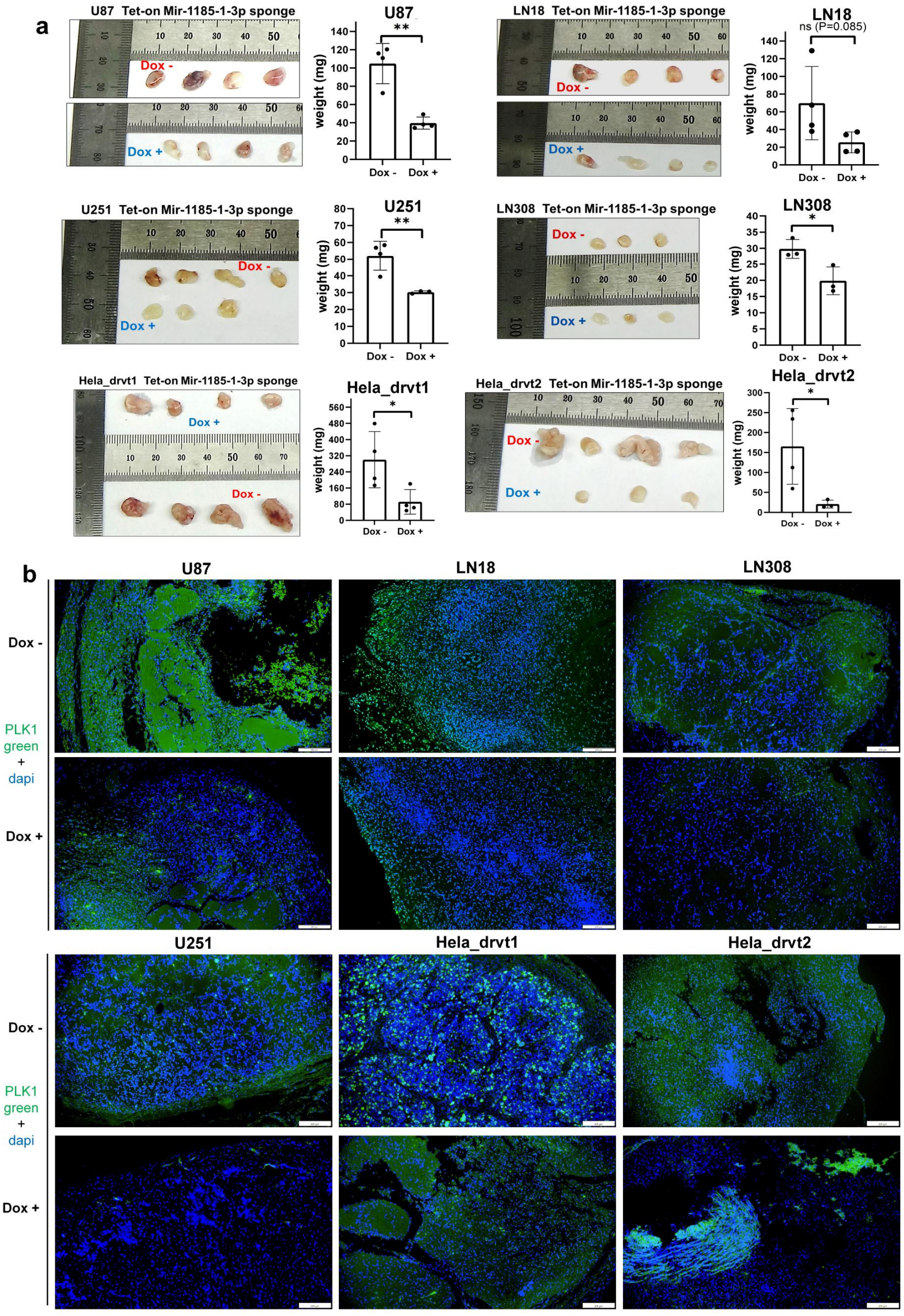
In vivo test of 4 gliomas and 2 Helas on xenograft model demonstrates the wide effectiveness on tumor growth inhibition and disruption of PLK1 expression through miR-1185-1-3p sponge method; a: photos of tumor sphere sizes and weights comparation, in which only 3 parallels were exhibited in U251 and Hela_drvt2 sponge teams due to failure to form tumor sphere on fourth parallel; b: TSA single-staining PLK1 on paraffin embedded section of tumor spheres; Scales stand for 200μm

### RNA-seq analysis result of miR-1185-1-3p inhibited gliomas and Hela cells

In accordance with the microRNA’s nature of interacting with multiple targeted genes affecting their more downstream effectors, plus the previous figures implying additional mechanism more than PLK1 inhibition, we performed RNA-seq to analyze the systematic influences of miR-1185-1-3p inhibition on 8 gliomas cell lines and 2 Hela derivative cells in which sponge sequence were validated effective for growth suppression. Part of the meaningful results were exhibited in fig 7. Fig 7a indicated that these tumor cell lines indeed exhibited several down-regulation of Molecular Hallmark gene sets with maximum consistency meanwhile supportive to tumor growth, Hypoxia (adaption), Epithelial-mesenchymal Transition (EMT) and glycolysis, all marked with specifical style of rectangles. Especially, first, for cell line Hela_drvt2 that showed growth suppression in xenograft model but without overall PLK1 down-regulation (actually it exhibited abnormal distribution), its GSEA result hit Hypoxia downregulation that is vital for in-vivo tumor growth/survival and may be responsible for the actual in-vivo suppression phenotype; Second, significant down-reg of Hypoxia and EMT were also enriched in glioma line T98G that was non-responsive of PLK1 abundance and cell viabilities. These results revealed additional systematical anti-cancer alterations miR-1185-1-3p sponge triggered and also indicated the outcome of these RNA-level overall inhibitions may not always induce in-vitro cell viability change. Fig 7b tested the RNA-level trends of PLK1 after miR-1185-1-3p sponge sequence expression and compared them with the protein-level semi-quantifications of same cell lines IF images shown in fig 3 and fig 4b (plus additional 2 unpresented non-overlapping parallel sights, respectively). As expected, PLK1 RNA-protein level inconsistency existed in most cell lines, but consistent RNA and protein decrease was also observed in minority of cell lines like SF188 (with significance) and a slight trend in U87 and U251, reflecting the microRNAs regulation nature towards 3′UTR targets.

**Fig 7:**
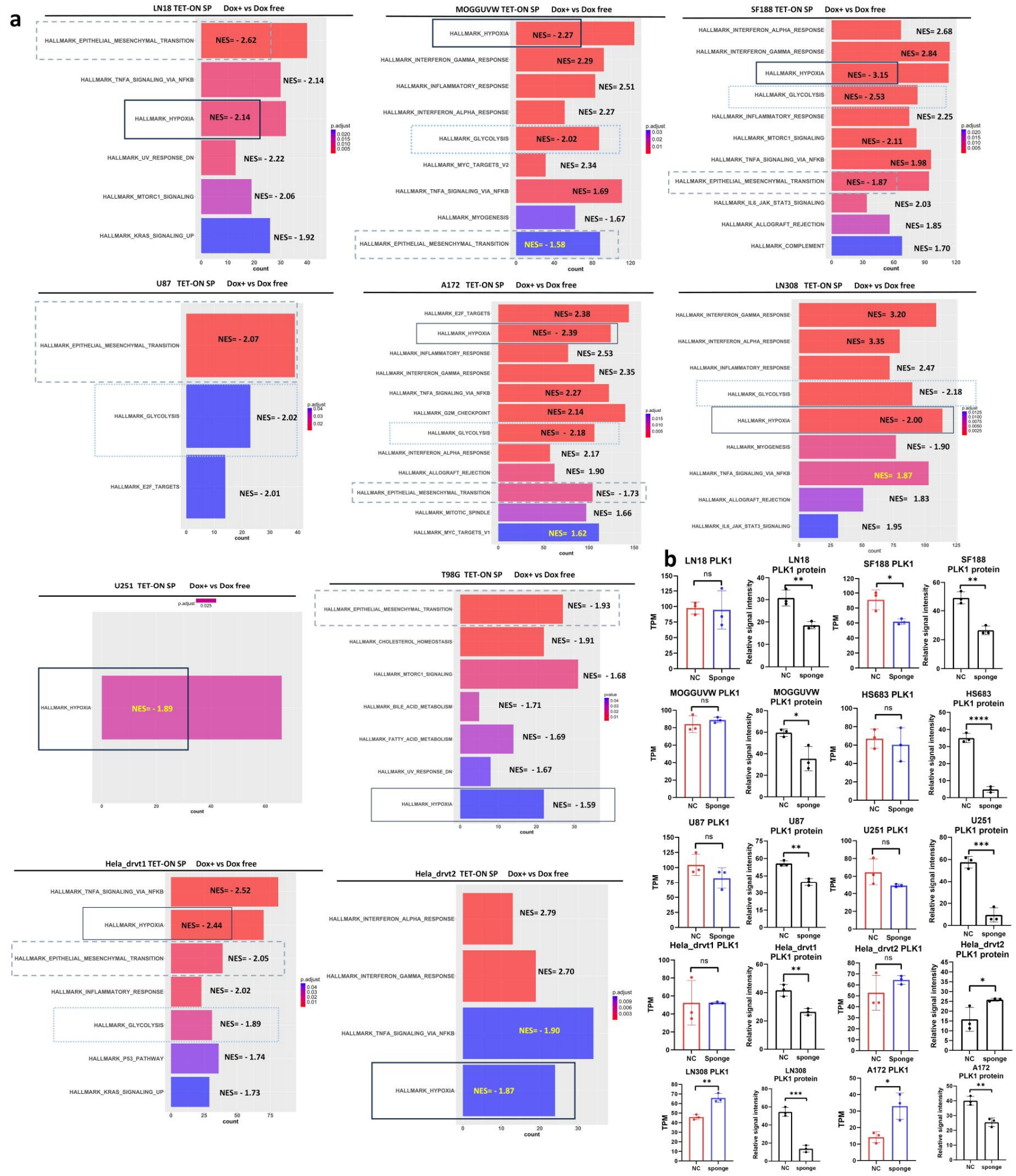
RNA-seq result of miR-1185-1-3p sponge samples of 8 gliomas and 2 Hela derivative cells exhibiting RNA-level systematic alterations beyond the PLK1 disruption; a: barplot visualization of representative GSEA results searching against MsigDB Hallmark set displays 3 consistently downregulated gene sets vital for tumor growth or adaption, marked in rectangles with different line colors and styles; no Hallmark set was significantly enriched on glioma cell line HS683 so its barplot not shown; **detailed core enrichment genes and their quantifications can be found in our supplemental files;** b: comparation between in-vitro PLK1 RNA-level expression and protein-level expression (semi-quantification relating 3 non-overlapping sights, including the shown one in fig 3) across 10 cell lines, demonstrating the trend of (but not necessarily occur, like the case in cell line SF188) mRNA-protein inconsistency related to the miR-1185-1-3p regulation on its target PLK1; NC means Negative Control (TET-ON stable cell lines plus dox free)

### MiR-1185-1-3p inhibition downregulates another 3′UTR interaction target LGALS8 in context-dependent manner

Considering the multiple interaction trait of microRNA to target genes, we exploited previously tested DIA proteomics data [13] (shown in supplementary files) combined miR-1185-1-3p-3′UTR interaction prediction and a series of TSA staining validations on in-vivo samples to search other regulated effectors benefit to tumor suppression. The identified results were exhibited as fig 8. First, we noticed joint upregulation of LGALS8, a miR-1185-1-3p targeted gene via 3′UTR interaction, in our DIA data under stable expression of miR-1185-1-3p sponge sequence (fig 8a-b). Then the TSA experimental result on paraffin-embedded sections under inducible sponge-seq-exp sections behaved apparent heterogeneity: LGALS8 was up-regulated or not changed on cell lines U87, LN18 and Hela_drvt1 (fig 8c), but down-regulated potently in another cell lines U251, LN308 and Hela_drvt2 (fig 8d). We also tested the mRNA level of the above cell lines (fig 8e): neither LGALS8 down-reg negative cell line U87, LN18, Hela_drvt1 nor potent LGALS8 down-reg positive cell line U251, LN308, Hela_drvt2 showed significant trend of mRNA alteration, indicating the translational repression rather than mRNA degradation of LGALS8 upon miR-1185-1-3p inhibition. Finally, fig 8f showed the real RNA-seq sequences of cell lines covering 3′UTR of LGALS8. Consistent with situations of PLK1, this LGALS8 response distinction is not due to 3 ′ UTR mutation, re-demonstrating this heterogeneous effect of miR-1185-1-3p inhibition is possible determined by context factors.

**Fig 8:**
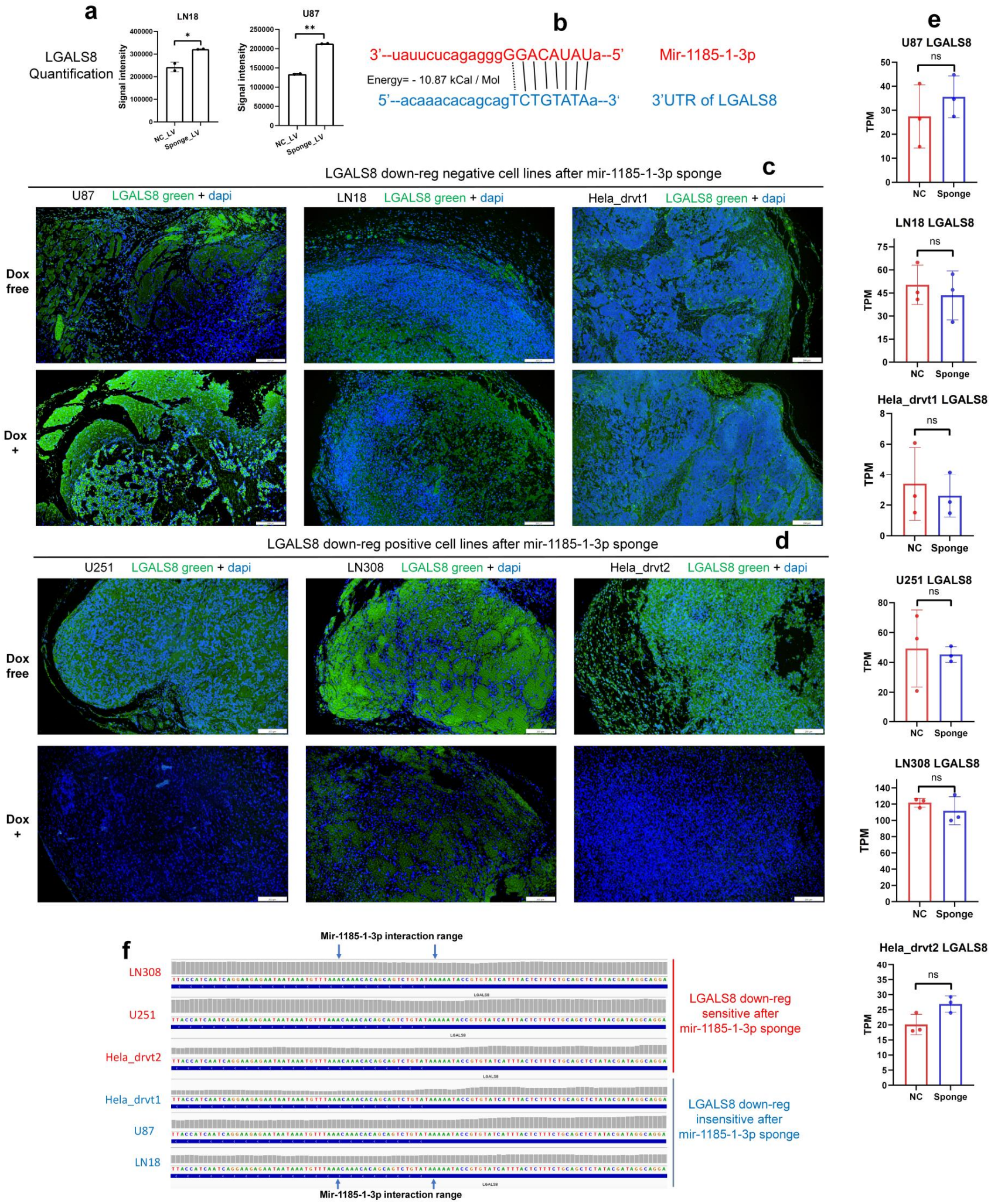
LGALS8 is identified as another miR-1185-1-3p targeting up-regulatory genes through 3UTR interaction meanwhile displays heterogeneous response in various cell lines after miR-1185-1-3p inhibition; a: Previous DIA-proteomics quantification barplots of LGALS8 on U87 and LN18 cell lines transfected with miR-1185-1-3p sponge lentivirus displayed its protein-level upregulation after microRNA inhibition; b: Predicted miR-1185-1-3p interaction with 3′UTR of LGALS8; c: In-vivo LGALS8 single-staining results of LGALS8-down-reg negative cell lines on paraffin embedded sections; d: LGALS8 single-staining results on sections of LGALS8-down-reg positive cell lines; e: RNA-seq quantification barplots indicating the mRNA-protein inconsistency of miR-1185-1-3p regulation on LGALS8; f: Visualization of RNA-seq coverage of LGALS8 3′UTR region interacting with miR-1185-1-3p across 6 cell lines; The LGALS8 down-reg sensitivity is non-relevant to 3′UTR sequence variation

### PLK1 and LGALS8 down-reg positive cell lines under miR-1185-1-3p inhibition shows specific patterns of marker gene expression

Summarizing the previous data of this study (fig1-4, fig 8), miR-1185-1-3p upregulation on PLK1 and LGALS8 behave cell line specific sensitivity independent of 3′UTR mutation. Though PLK1 upregulation effectiveness was validated wide-spectrum across most gliomas (9 cell lines validated), the exception of glioma cell line T98G exists indeed. The different response of LGALS8, a reported tumor growth facilitator by regulating cell-cycle, metastasis, angiogenesis and tumor survival by modulating microenvironment supportive to immuno-evasion [19–21], reiterate the discriminative requirement. The distinct effects on Hela_drvt1 and Hela_drvt2 indicates a more delicate model of recognition surpassing simple cell line identification. Therefore, gene expression was possible discrimination factor. Following the workflow shown as fig 9a, representative marker genes expression recognizing LGALS8 and PLK1 down-reg sensitivity were shown as fig 9b and fig 9c, respectively, displaying specific patterns. Complete result lists exhibited in supplementary files. ZNF215 and another 2 noncoding genes (no protein products) were hardly expressed in LGALS8 down-reg positive cell lines; Meanwhile 7 representative marker genes reflecting PLK1 down-reg sensitivity were exhibited that all of them not expressed at all in down-reg negative lines and appear to express in all or part of PLK1 down-reg positive cells. These marker genes may be useful for further exploration and application.

**Fig 9:**
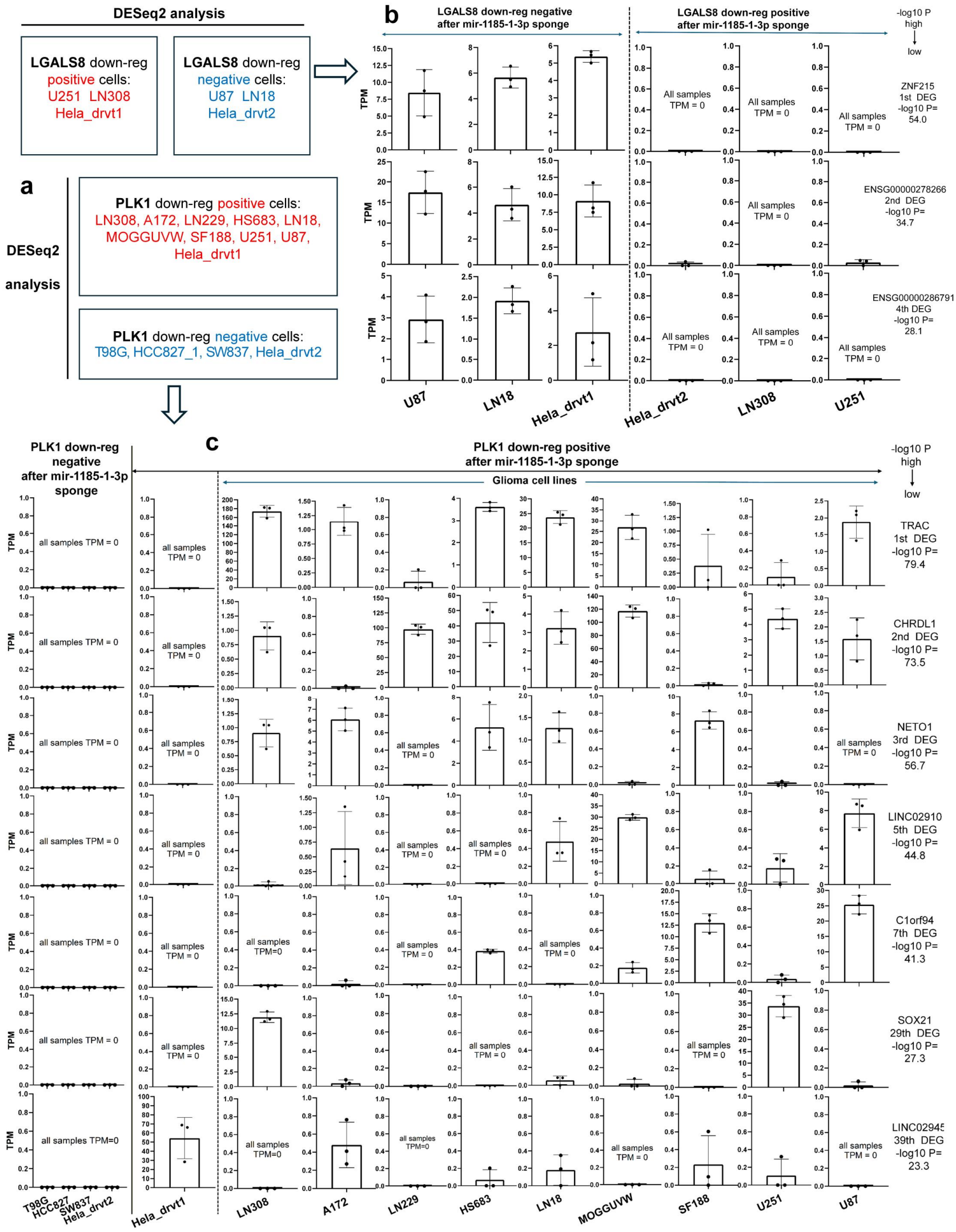
Several genes were identified as markers reflecting down-reg sensitivities of PLK1 or LGALS8 after miR-1185-1-3p inhibition via sponge method; a: workflow diagram of the identifications; b: 3 representative identified marker genes reflecting the LGALS8 down-reg sensitivity among 6 validated cell lines; c: 7 representative candidating markers reflecting the PLK1 down-reg sensitivity across 14 validated cell lines.

### Experimental Validation of CHRDL1 and ZNF215 as context determinant factors regulating PLK1 and LGALS8 responses to miR-1185-1-3p sponge

Based on analysis in fig 9, we used lentiviral method to validate the real modulating effect of one of the diff-expression candidates, CHRDL1 and ZNF215, on PLK1 and LGALS8, respectively. Cell lines within or beyond the training set shown in fig 9a were adopted for experiments. These results were exhibited in fig 10 (main positive results) and several additional supplementary figures (fig S2, S3 and S4). Contents of fig10a-c demonstrated the amplification role of CHRDL1 on miR-1185-1-3p sponge-triggered PLK1 downregulation: CHRDL1 OE plus sponge sequence expression consistently strengthened the PLK1 decreasing foldchanges, and compared to control team (Vec + Dox free) successfully inhibited PLK1 abundance in T98G; While in another 2 lines SW837 and HCC827_2, though CHRDL1 OE plus sponge failed to achieve overall PLK1 downregulation compared to control teams, the consensus elevation of down-reg foldchange (fig 10b) should not be ignored and this phenomenon also implied that CHRDL1 is not the only context determinant positively regulating miR-1185-1-3p sponge/ PLK1 downregulation axis in related cell lines. The cell viability results in fig S2 re-demonstrated this discovery in IF images of fig 10a: PLK1 expression level positively correlated with high cell viabilities in T98G, SW837 and HCC827_2, which is consistent with previous results in fig 2-3, fig S1 and background knowledge (PLK1 is vital for tumors by regulating cell proliferation/survival). Fig 10d–f showed the effect of ZNF215 overexpression combining miR-1185-1-3p sponge on LGALS8, another 3′UTR target of this microRNA: ZNF215 attenuates the extent of LGALS8 downregulation induced by miR-1185-1-3p sponge and can even reverse the expression trend of LGALS8, leading it to upregulation under miR-1185-1-3p sponge. These testing results across 6 cell lines in all supported the original identification trends in fig 9: CHRDL1 expressed in PLK1 down-reg positive cell lines and ZNF215 existed in LGALS8 down-reg negative lines. Finally, fig 10g showed 2 representative cases: though CHRDL1 or ZNF215 OE apparently altered PLK1 or LGALS8 protein abundances on Immune fluorescence images (fig 10a, d) and therefore amplified or attenuated/reversed extents of miR-1185-1-3p sponge-triggered alterations, respectively, their corresponding RNA-level abundance are not affected.

**Fig 10:**
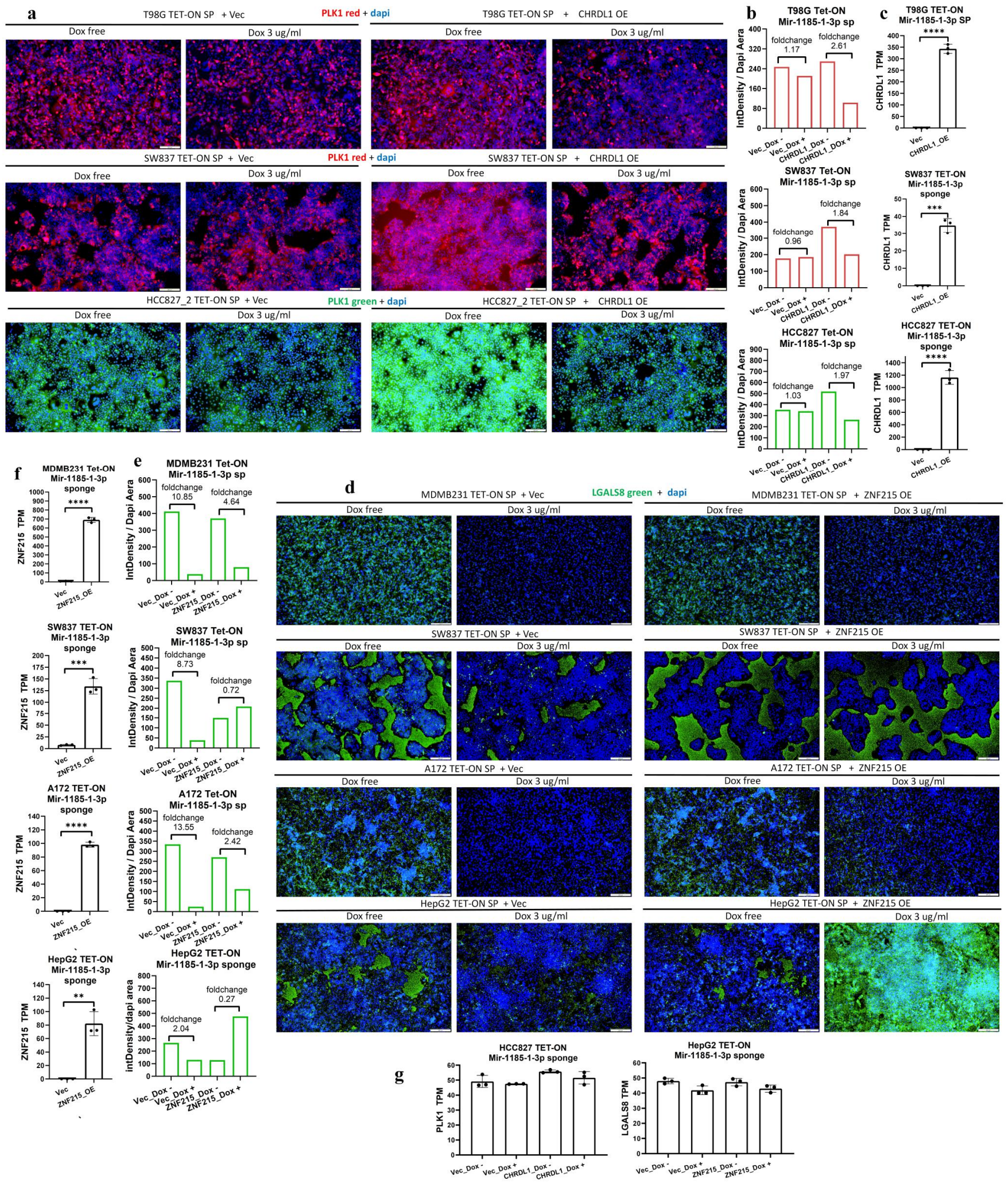
Experimental validation of the strategy of sponge sequence OE plus CHRDL1 or ZNF215 OE in several cell lines demonstrates that CHRDL1 intensifies the miR-1185-1-3p sponge-mediated downregulation of PLK1, whereas ZNF215 attenuate the miR-1185-1-3p sponge-mediated downregulation of LGALS8 or even reverse the regulation trend by shifting LGALS8 level to upregulation; a:Immunofluorescence staining of PLK1 in T98G, SW837 and HCC827_2 cells with CHRDL1 overexpression plus sponge expression; Scale bars stand for 200 μm; b: Semi-quantitative analysis of the whole-sight fluorescence intensity of images shown in a; c: TPM values of CHRDL1 from RNA-seq data of the three cell lines in a, confirming robust CHRDL1 overexpression; d: Immunofluorescence staining of LGALS8 in MDMB231, SW837, A172 and HepG2 cells with ZNF215 overexpression plus sponge expression; Scale bars, 200 μm; e: Semi-quantification analysis of whole-field fluorescence intensity for images shown in d; f: TPM values of ZNF215 from RNA-seq data of the four cell lines in d, confirming robust ZNF215 overexpression; g: RNA expression levels of PLK1 or LGALS8 under CHRDL1 OE + sponge OE or ZNF215 OE + sponge OE conditions in two representative cell lines HCC827_2 and HepG2, indicating that the regulatory effects of CHRDL1 on the miR-1185-1-3p/PLK1 axis and ZNF215 on the miR-1185-1-3p/LGALS8 axis do not alter the mRNA abundance of their corresponding targets.

Furthermore, fig S3 introduced the overall design and exhibition strategy of CHRDL1/ZNF215 functional validation assays (fig S3a) and showed additional unexpected results of these assays (fig S3b-c). The first line of fig S3b showed the up-regulatory, not down-reg effect of miR-1185-1-3p sponge induced LGALS8 alteration in T98G, though its background ZNF215 expression is zero that LGALS8 should have been down-regulated according to identification result of fig 9. This phenomenon indicated that, similar to CHRDL1 described above, ZNF215 is not the sole contextual determinant governing the responsiveness of LGALS8 to the miR-1185-1-3p sponge, either. Other unknown determinants must exist in T98G cells that dictate the characteristic LGALS8 upregulation triggered by the miR-1185-1-3p sponge under absent of ZNF215. But ZNF215 overexpression in T98G indeed slightly increases the microRNA sponge induced LGALS8 upregulation foldchange, consistent with the trend displayed in fig 10d, proving its negative regulation role on miR-1185-1-3p sponge/ LGALS8 downregulation axis. The second and third rows illustrated crosstalk between contextual regulators CHRDL1 and ZNF215 in the microRNA sponge–target regulatory axis. CHRDL1 overexpression (a positive contextual determinant of miR-1185-1-3p sponge/PLK1 downregulation axis) drastically reverses LGALS8 expression in HepG2 cells under miR-1185-1-3p sponge, while ZNF215 overexpression (a negative contextual determinant of miR-1185-1-3p sponge/LGALS8 downregulation axis) substantially modulates PLK1 levels in HCC827 cells. These striking effects are not accompanied by obvious changes in LGALS8 or PLK1 mRNA (not shown; validated in supplementary file 1, RNA-seq readcount list). The experimental results shown in the fourth row for the A172 cell line indicated that, although the single miR-1185-1-3p sponge reduces PLK1 expression in this cellular context, CHRDL1 overexpression abolishes this sponge-mediated PLK1 downregulation. These findings highlight that the amplifying effect of CHRDL1 on the miR-1185-1-3p sponge/PLK1 downregulation axis is also context-dependent and not functional in every cell lines. The observation is consistent with the earlier results in fig 9, in which A172 cells are classified as PLK1 downregulation-sensitive cells under sponge treatment however exhibit nearly endogenous null expression of CHRDL1. This negative case combining positive results in fig 10a-c and a series of original identifications in fig 9c confirms that multiple contextual determinants converge on the same regulatory axis and exert their expected effects only in a matched correct cellular environment.

Finally, fig S4 supplied LGALS8 3′UTR coverages visualization of new-added cell lines validating CHRDL1 and ZNF215 by testing LGALS8 level under miR-1185-1-3p sponge, which cell lines were beyond the exhibition of fig 8f. As earlier proved, response distinction of LGALS8 is not due to 3′UTR bases mutation.

### MiR-1185-1-3p sponge induced RNA-level systematical alterations on non-glioma cell lines and outcome in xenograft model

Now return to the influences of miR-1185-1-3p sponge on non-glioma cell lines. The previous fig 4 indicated that microRNA functional blocking can induce cell growth inhibition without suppressing PLK1 expression in non-glioma cell lines, combining the discordant case of Hela_drvt2 between in vitro (fig 4, microRNA sponge failed to inhibit viability) and in xenograft model (fig 6, apparently suppressed tumor growth), emphasized, first, systematical alterations should be considered in these non-glioma lines just like fig 7a showed, and second, tumor suppression role should be preferentially validated in-vivo because it is possible to be non-responsive in-vitro under same interventions. According to these principles, RNA-seq GSEA and xenograft model results of additional 4 non-glioma tumor cell lines (Helas excluded because they have been validated previously in fig 6-7) under miR-1185-1-3p sponge were showed in fig 11. Previously identified universally down-regulated gene sets, Hypoxia adaption and Glycolysis gene sets were discovered downregulated again in HepG2 and MDMB231, but these consensus enrichments did not appear in SW837 and HCC827 on cell level (fig 11a). Then fig 11b and fig 11c showed tumor sphere size and weight, in which the suppression effect in MDMB231 and HepG2 were anticipated, but the trends were out of expected on cell lines SW837 and HCC827: Though gene sets related to tumor facilitation was RNA-level enriched in SW837 (the upregulation of Oxidative phosphorylation and E2F targets related to cell cycle regulation), it actually behaved suppression trend of tumor growth on nude mice subcutaneous tumor spheres (though not significant on weight); A repeating experiment of SW837 sponge also showed similar trend (Fig S5). In HCC827, miR-1185-1-3p inhibition with sponge sequence yet promoting tumor growth apparently, completely distinct from other cell line case. Aiming at this unique case of HCC827, we also selected 3 pairs of tumor spheres (as fig 11b indicated) for RNA-seq, results shown in fig 11d. Unexpected again, same intervention on HCC827 between in vitro and in vivo caused quite distinct GSEA results, and although miR-1185-1-3p sponge was proved elevating tumor growth, the in vivo sample GSEA result unexpectedly acquired downregulation of Hypoxia adaption, EMT, and Myogenesis [22, 23] that supportive to tumor progression or related to bad prognosis. The SW837 tumor sphere RNA-seq trials were failed because alignment rates of RNA-seq fastq files from 2 batches of samples (fig 11b, SW837 image and fig S5) were considerable low (alignment rate lower than 20% that apparently unreliable for analysis, whereas the rates of HCC827 tumor spheres all >70%), reflecting unique nude-mice tumorigenic nature of this cell line. Its GSEA result was thereby not shown.

**Fig 11:**
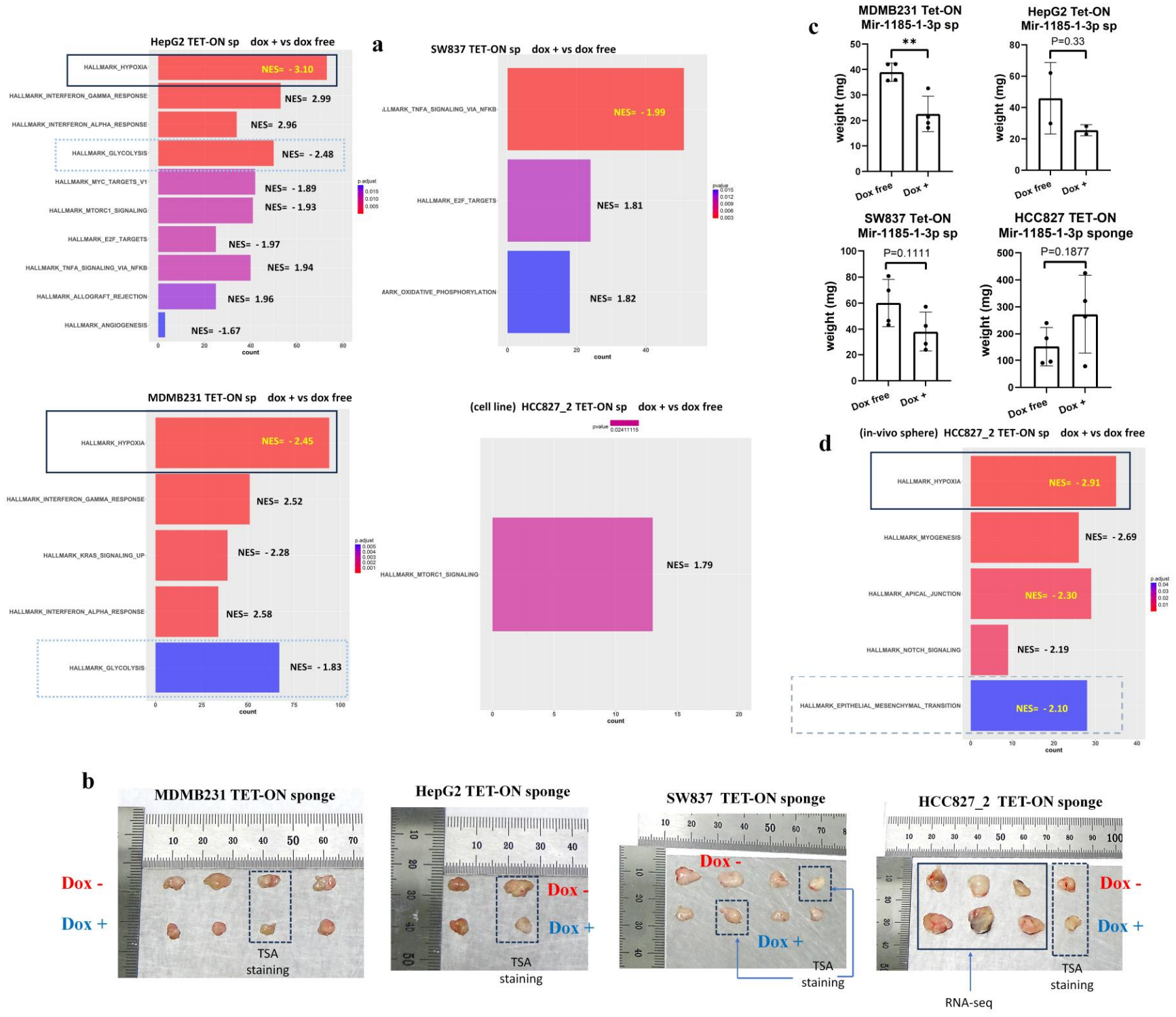
GSEA visualization of cell-level RNA-seq data, comparison of in vivo tumor sizes across 4 non-glioma tumor cell lines upon expression of miR-1185-1-3p sponge sequence, and GSEA display of a unique case, HCC827 in-vivo tumor sphere samples; a: Complete enrichments of GSEA results against the Molecular Signatures Database (MSigDB) Hallmark gene set collection from in vitro RNA-seq of the four non-glioma cell lines. The previously frequently observed significantly downregulated Hallmark sets, Hypoxia and Glycolysis, are identified again and highlighted with boxes in the same style; b: Comparison of tumor volumes from subcutaneous xenograft assays in nude mice; c: Comparison of tumor weights; d: Full list of significantly enriched Hallmark gene sets derived from RNA-seq data of HCC827 xenograft tumor spheres, which exhibited tumor promoting phenotype and meanwhile indicating RNA-level alterations under identical condition between in-vitro and in-vivo can be different

### Protein-level validation of enriched systematical alterations using TSA assays across multiple tumor spheres

Integrating the preceding results (PLK1-independent suppression of cell growth shown in fig4, together with the GSEA enrichment results in fig7a and fig11a), it is necessary to test the real influence of these RNA-level response on protein expression. TSA (Tyramide signal amplification) multiplex assay was applied. We first validated the highest consistent hit of GSEA across related cell lines, Hypoxia adaption (fig 7, fig 11), by staining several known hypoxia responsive/adaptive genes in tumors, NDRG1, VEGFA, CXCR4 and CA9 (all reported activated under hypoxia condition by transcription factor HIF1) [24–32] across 4 non-glioma cell lines (shown in fig 12) and precedingly shown Helas and glioma cell line U251 (shown as fig 13).

**Fig 12:**
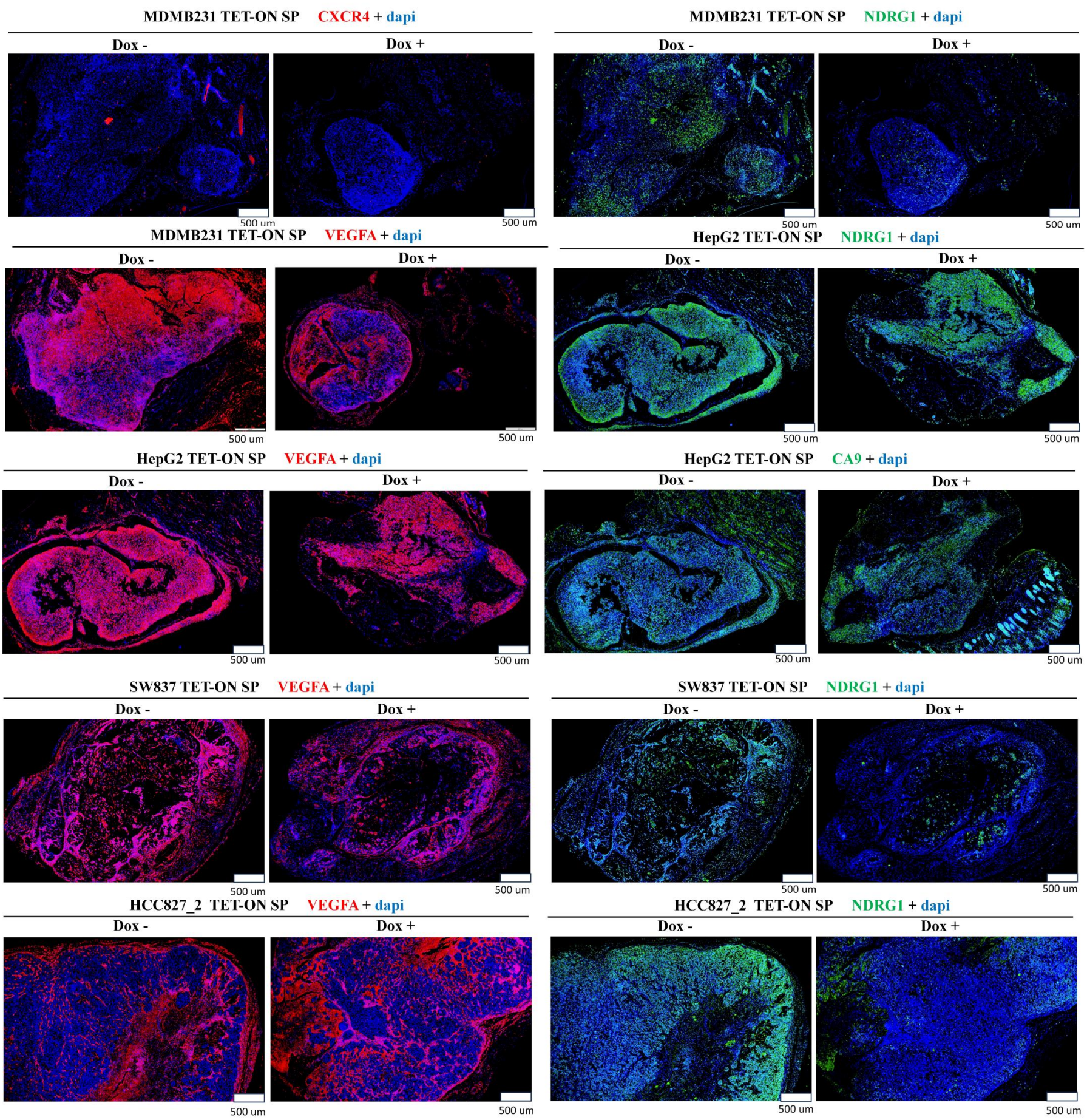
TSA assay results on 4 non-glioma cell lines under miR-1185-1-3p sponge, shown in fig 11 staining hypoxia adaption related genes including NDRG1, VEGFA, CXCR4 and CA9, indicating a consistent less-adaptive trend of Hypoxia across these 4 non-glioma tumor cell lines. Notes: 1: SW837 that without GSEA Hypoxia set downregulation enrichment also behaved consistent protein-level downregulation of Hypoxia adaptive signature, including VEGFA and NDRG1; 2: miR-1185-1-3p sponge non-suppressive HCC827 showed discordant VEGFA protein-level upregulation that was opposite to the RNA-level trend shown in fig S6

**Fig 13:**
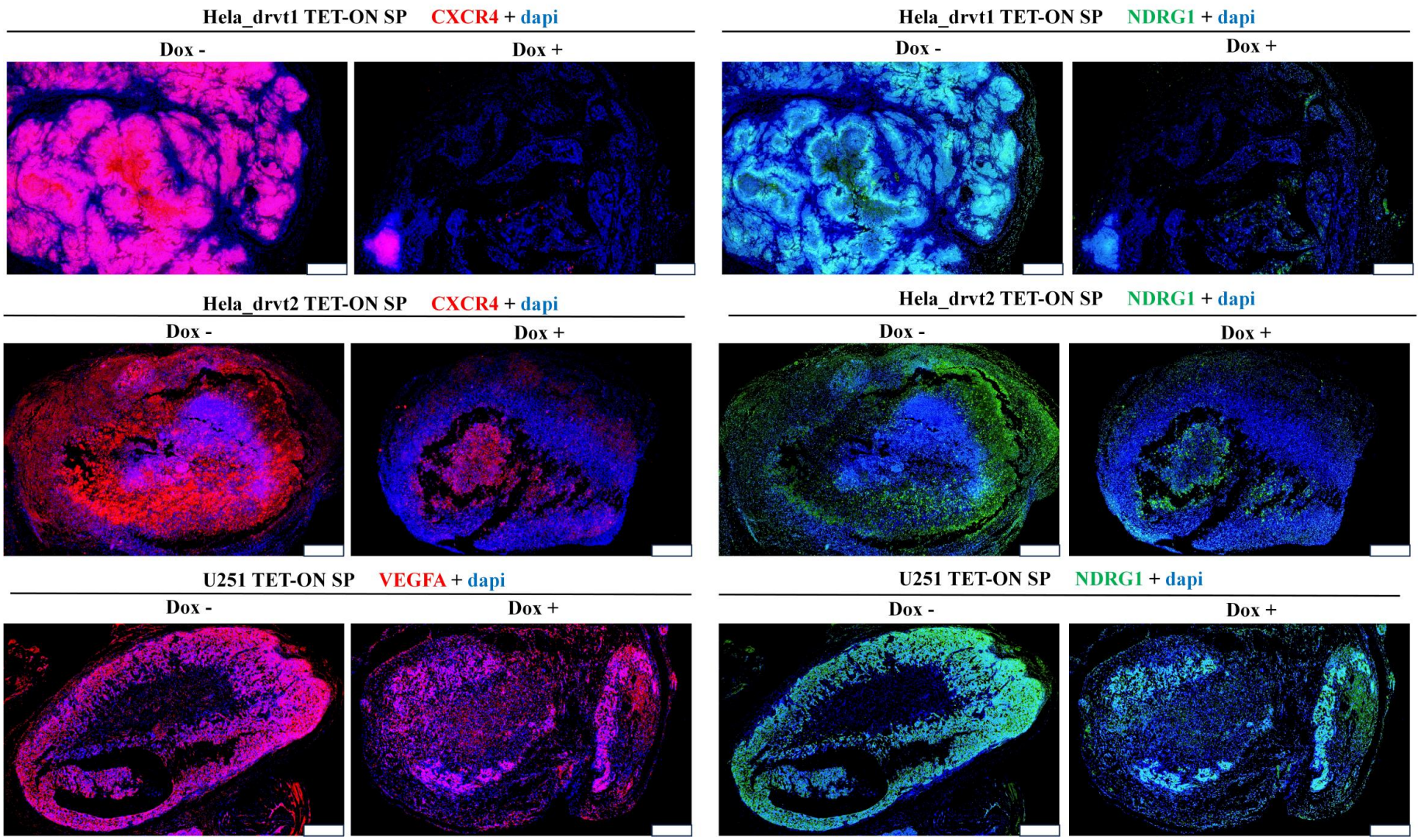
TSA assay results on previous glioma and Hela cell lines shown in fig 6 staining hypoxia adaption related genes including NDRG1, VEGFA and CXCR4 indicating a consistent less-adaptive trend of hypoxia; Scales stands for 500μm

As fig 12 and fig 13 shown, across 7 related tumor cell lines, NDRG1, a marker gene that reported should have been upregulated in tumors to assist for hypoxia stress adaption of tumor growth in vivo [30, 31, 33] was consistently downregulated. This trend combining the previous Hypoxia set downregulation in GSEA results, indicated that miR-1185-1-3p sponge attenuated the hypoxia adaption; Meanwhile NDRG1 itself was also reported an oncogenic gene, its inhibition causes lower tumor growth, sensitized anti-cancer drug or radio-therapy efficacy, suppressive immune-microenvironment against tumors, good prognostic, and apoptosis plus attenuated anerobic glycolysis in several type of cancers[34–38]. Another 3 known tumor-supportive genes upregulated under hypoxia by transcription factor HIF1, VEGFA, CXCR4, CA9 were also down-regulated with varying extents by miR-1185-1-3p inhibition, except in cell line HCC827 (fig 12-13). In this case, suppression of miR-1185-1-3p exerts oncogenic effect (fig 11b), with the VEGFA protein-level up-regulated compared to other cell lines and the truth that VEGFA was RNA-level downregulated in tumor sphere samples (fig S6).

We also tried the staining of classical hypoxia-adaptive transcription factor HIF1A across 7 tumor cell lines that were confirmed less adaptive to hypoxia, in which the downregulated genes on protein or RNA level (fig 12, fig 13, fig S6) are transcribed by HIF1A’s activation. These results were shown in fig S7. Beyond our expectation, HIF1A did not behave consistent protein-level downregulation, whereas HIF1A upregulation (in SW837 and 2 Hela derivative lines), classical downregulation (in MDMB231, HepG2 and U251) and overall non-change (in HCC827) were all possible. These results indicate that the downregulation of hypoxia-related genes induced by miR-1185-1-3p inhibition is not completely achieved via degradation of the canonical hypoxia regulator HIF1A; Instead, more sophisticated regulatory factors are involved.

Except for this most consistent miR-1185-1-3p sponge induce systematic alteration, Hypoxia adaption set, other downregulated sets that are less consistent but also vital for tumors should not be ignored. Fig 14 exhibited protein-level TSA staining result of proteins belonging to less consistent downregulated sets in corresponding cell lines. Core enrichment of down-regulated EMT set in U87 (fig 7a), classical oncogene and inhibiting target for tumor suppression, SNAI2 [39–41] was protein-level downregulated (fig 14a). Glycolysis set belonging HK1 and SLC2A1 (glut1), vital for hepatocellular carcinoma [42–45] and breast cancer growth [46, 47], were downregulated (fig 14b-c); HMGA1[48–50] and HMGB2[51–54], core enriched genes of the E2F target set downregulated in HepG2, their inhibitions were reported suppress hepatocellular carcinoma progression via inhibiting proliferation, cell cycle regulation, migration/invasion, chemo-resistance, CD8⁺ T cell anti-tumor activity and inducing apoptosis; They was demonstrated protein-level inhibited by the miR-1185-1-3p sponge (fig 14d). These cell-line specific alterations reflect multi-targets and context-dependent nature of miR-1185-1-3p regulation. Although less generalizable than the hypoxia-related downregulation shown in fig 12 and 13, these less generalizable global changes should not be overlooked when considered alongside the validated protein trends and the biological functions of these proteins.

**Fig 14: TSA.**
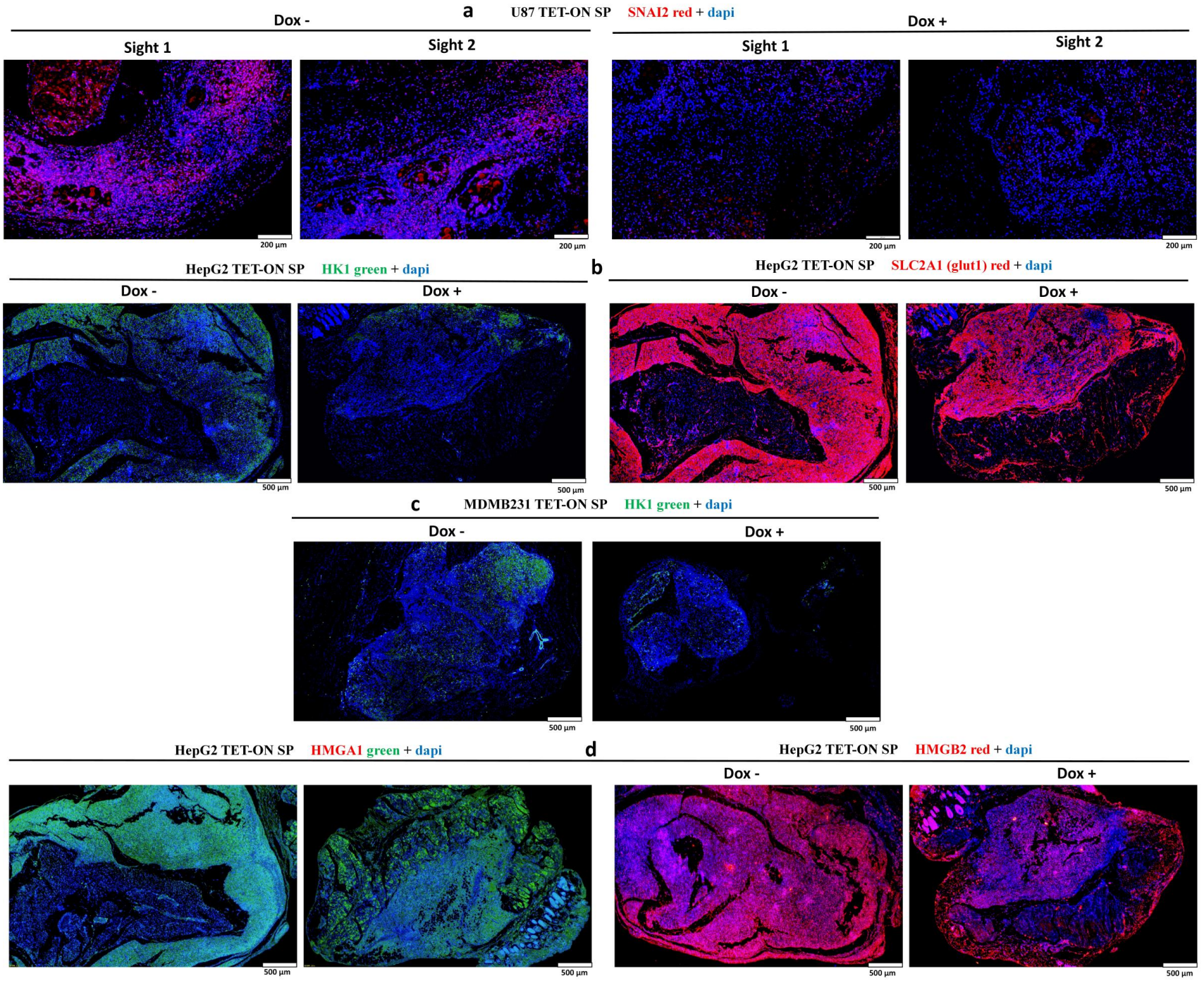
results staining core enrichment genes of less-consistently enriched genesets, meanwhile vital for tumor supporting, in corresponding cell lines; a: Staining result of SNAI2, core enrichment of “EMT gene set” in cell line U87; b: TSA result in cell line HepG2 staining “Glycolysis” set-derived core enrichment, HK1, SLC2A1; c: Result of “Glycolysis set” assigned core enrichment gene, HK1 in cell line MDMB231; d: Result of “E2F target related to cell cycle regulation” set-acquired core enrichment gene, HMGA1 and HMGB2 in HepG2

### Emphasis of the context-dependent manner and non-reciprocal regulation form of miR-1185-1-3p regulation

As a microRNA-focused study, the luciferase reporter assay is a classical experiment for validating interactions between microRNAs and 3′UTRs. HEK293T serves as the standard model cell line for this assay, which accommodates exogenously transfected microRNAs and 3′UTR-containing reporter plasmids; the luciferase activity is measured to evaluate the interaction and regulatory effects of the microRNA. But the previous results in main text and supplementary figures of this research have manifested a potent background-determinative phenomenon: identical condition of miR-1185-1-3p sponge can induce different response on same 3′UTR target’s expression in distinct tumor cell lines. To evaluate the reliability of this canonical luciferase assay on interactions demonstration of miR-1185-1-3p to its targets, miR-1185-1-3p sponge and overexpression in Hek293T context is necessary, so responses of two 3′ UTR targets PLK1 and LGALS8 were exhibited. These results were shown in fig 15. In model cell line of luciferase assay, Hek293T, miR-1185-1-3p are canonical downregulatory microRNA, with miR-1185-1-3p inhibition upregulating PLK1 (rather than downregulation as previous gliomas and Hela_drvt1 lines) and miR-1185-1-3p overexpression downregulating LGALS8 compared to null vector and negative control miRNA team. Moreover, reversing interventions does not induce opposite outcome, indicating a non-reciprocal regulation form of miR-1185-1-3p to its 3 ′ UTR targets. These findings validate the unique features of miR-1185-1-3p and demonstrate that the canonical luciferase reporter assay is not a suitable method for this study.

**Fig 15:**
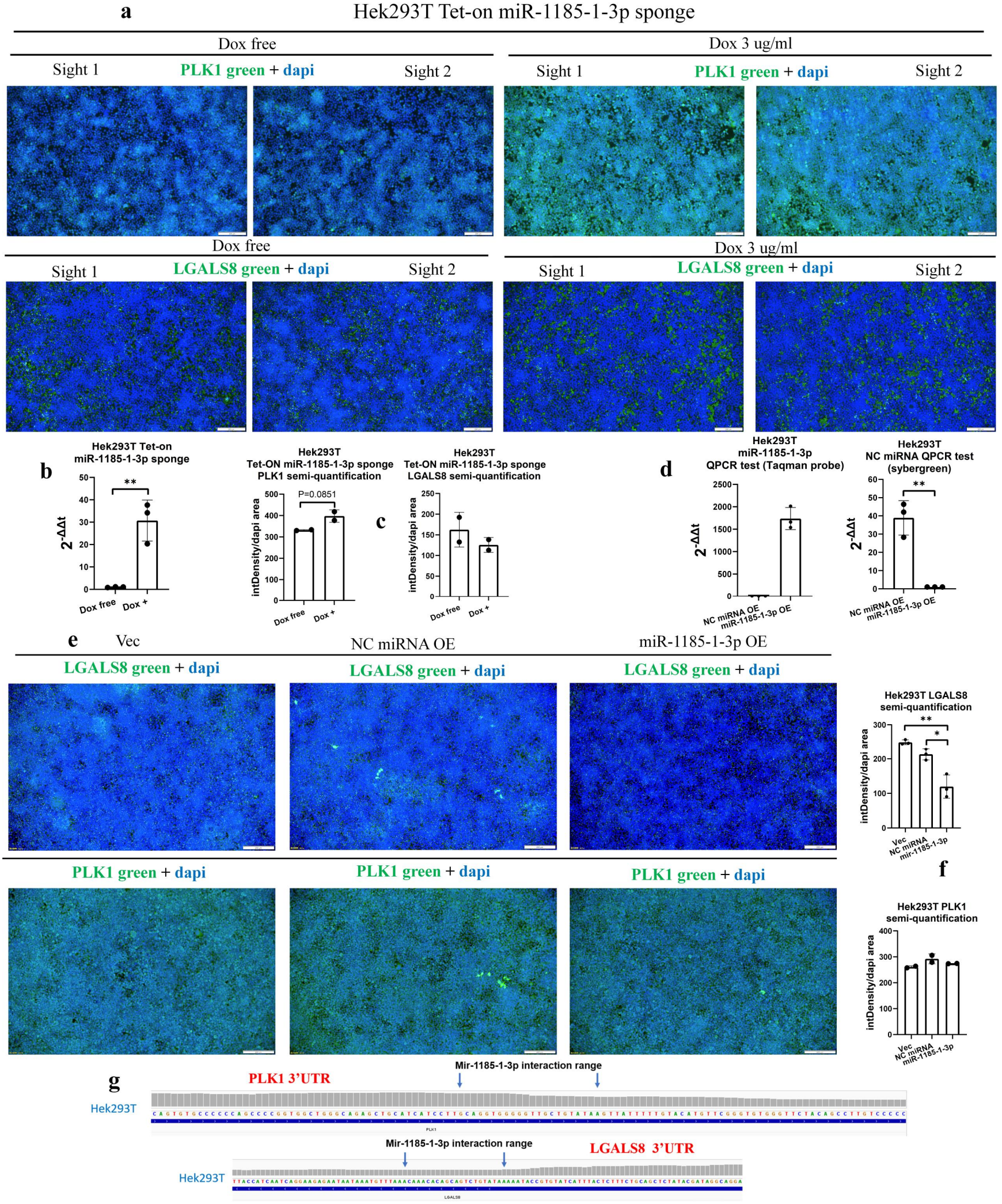
Unlike in previous tumor cell lines, miR-1185-1-3p behaves classical down-regulatory role in model cell line Hek293T, indicating potent context-dependent manner of miR-1185-1-3p up-regulatory effect meanwhile showed additional non-reciprocal regulation form: reversive intervention do not induce opposite alteration of targets expression trend; a: IF results staining PLK1 and LGALS8 (miR-1185-1-3p 3′UTR interaction targets) in Hek293T expressing miR-1185-1-3p sponge sequence, 2 non-overlapping sights were exhibited respectively; b: QPCR result testing the sponge sequence expression; c: semi-quantification result of 2 displayed IF whole-sights; d: QPCR results testing miR-1185-1-3p or Negative control microRNA in cell line Hek293t overexpressing these microRNAs; e: IF results staining PLK1 and LGALS8 in Hek293T with NC miRNA or miR-1185-1-3p overexpression; f: semi-quantification results of 2 or 3 non-overlapping whole-sights, in which one representative sight was shown in e respectively; g: IGV visualization results of RNA-seq reads coverage of 3′UTR interaction regions of PLK1 and LGALS8; No apparent base variation within or near the interaction region of 3′UTRs in Hek293T were detected

Subsequently, we performed in situ overexpression of miR-1185-1-3p in 7 previously validated tumor cell lines: glioma lines U87, U251 and LN308, two Hela derivative lines (HeLa_drvt1 and HeLa_drvt2), breast cancer cell line MDMB231 and rectum adenocarcinoma line SW837, to explore the effects of miR-1185-1-3p overexpression on its 3′UTR targets and global transcriptional alterations acquired from GSEA. These results were shown in supplementary figures including fig S8 (cell viabilities and microRNA QPCR results), fig S9 (in-vitro IF result staining 3′UTR targets of miR-1185-1-3p, PLK1 and LGALS8), and fig S10 (in-vitro RNA-seq GSEA result of miR-1185-1-3p OE samples). General to say, miR-1185-1-3p also exhibited a strong non-reciprocal regulatory pattern and context-dependent distinction of regulations across these cancer cell lines. As shown in fig S9, none of these lines showed upregulation of PLK1 or LGALS8 upon miR-1185-1-3p overexpression; These 2 proteins were non-changed or even slightly downregulated (for example, PLK1’s trend in U87). Although five of these 7 cell lines (excluding HeLa_drvt2 and SW837) exhibited reduced cellular viability upon miR-1185-1-3p sponge treatment in our earlier experiments, these five lines did not consistently show increased viability upon miR-1185-1-3p overexpression (shown in fig S8a). Only LN308 and MDMB231 displayed the expected upward trend. The fig S10 displayed GSEA under miR-1185-1-3p OE indicates that global alterations induced by miRNA overexpression are not an approximate reverse of the enrichment profiles from miRNA suppression by sponge sequence OE, with many extra gene sets gaining significant enrichment. Even the gene sets robustly enriched under microRNA suppression, like the most consistently downregulated hypoxia-adaptive signature, may remain significantly downregulated in multiple cell lines upon microRNA overexpression, or display expected significant upregulation (in GSEA result of U87 and LN308). These collective experimental observations advance our understanding of miR-1185-1-3p-mediated regulation.

## Discussion

MicroRNAs are well-known for its down-regulatory effect, either through translational regression or mRNA degradation via uncomplimentary binding of 3′UTR of target genes [16].However, up-regulatory microRNAs were also discovered although the published literatures amount is very low by now. The earliest publication of up-regulatory effect of microRNAs via 3′UTR binding was at 2007[12]. In this report, dual luciferase reporter systems (cloned into 3′UTRs) plus microRNAs were co-transfected to HEK293T and Hela cell lines; miR-369-3/TNFα and Let-7/HMGA2 upregulation axis assisted by AGO2 and FXR1 were confirmed——This framework validated true specifically under serum depletion. Over ten years later at 2020, a research discovered miR-93-5p upregulate MAP3K2 via interacting with its 3′UTR in hepatocellular carcinoma [55] and ELAVL1 (HuR) was demonstrated promoting this microRNA-mediated MAP3K2 upregulation in hepatocellular carcinoma cell line MHCC97H [56]; A literature published at 2021 demonstrated miR-124 (miR-9/9*-124) synergized with ELAVL3 upregulating PTBP2 and other neuronal genes to mediate the neuronal transition of fibroblasts both in original patient-derived fibroblasts and in dual-luciferase assay on co-transfected HEK293T [57]. But the author also mentioned this upregulation showing context-dependent heterogeneity in various cells. Next, in 2022 several microRNAs like miR-221-5p and miR-212-5p were proved upregulate ST6GAL1 in various cancer cells——this axis is positively regulated by AGO2 and FXR1 but negatively regulated by TNRC6A where TNRC6A knocking down intensified microRNAs-induced ST6GAL1 upregulation [58]. The following study of this team reveals the up-regulatory function of miR-146a-5p, 21-5p, 155-5p on CD98hc, ST3GAL1, ST3GAL2 in melanoma [59]. MiR-320a was discovered upregulating LRWD1 in a AGO2/FXR2 dependent way in human testicular embryonic carcinoma cells[60]. A recent study showed that miR-891b upregulates reporter signals by interacting with the 3′UTR of B3GLCT in Hek293T luciferase reporter assays. This up-regulatory effect relies on a characteristic secondary structure formed by the miRNA–3′UTR complex. Mutating the wild-type B3GLCT 3′UTR to preserve this structure while accommodating other miRNAs enables both sequence-similar miR-891a-5p and unrelated miR-30b-5p to increase reporter activity upon binding to their matched mutant 3′UTR constructs[61]. Taking together these studies, up-regulatory microRNAs tend to happen in cancer cells and neuron-like cells, requiring assistance of AGO2/FXR1/2 or other genes (both positive and negative regulations possible) plus characteristic secondary structures of miRNA 3′UTR complex, and existing clues to behave in a context-dependent manner (upregulation axis valid only in specific cells).

Our previous study identified 3 up-regulatory microRNAs, miR-1301-3p, miR-12135 and miR-1185-1-3p partly intermediating the PLK1 downregulation in VAMP5 KD or VAMP5 KD plus NDRG4 OE process on their corresponding glioma cell lines, indicating their independent therapeutic targets potential for gliomas. However, inhibition on 2 of them, miR-12135 and miR-1185-1-3p, behaved in a cell line specific manner even in different lines of the same glioma type. Therefore, it is essential to test the effectiveness/generalizability of these therapeutic candidates on other lines.

We chose miR-1185-1-3p for validation in this study. Inhibition test on gliomas demonstrates the wide-spectrum suppression on PLK1, a vital gene for cancer progression/survival [62, 63] (fig S1) across most glioma cell lines (fig 2-3) although invalid in T98G (fig 1f-g). Validations on 6 non-glioma cell lines (fig 4) only proved the PLK1 and growth suppression effectiveness on Hela_drvt1, indicating the heterogeneity in other cancer types. Cell cycle test (fig 5) showed a detectable G1 phase retention with various extents on majority of PLK1-down-reg cell lines (MOGGUVW, LN18, SF188, HS683, Hela_drvt1) and not altered on down-reg-negative Hela_drvt2, meanwhile same PLK1-down-reg positive U87 and U251 behaved unique cell cycle alterations distinct from the former series, indicating the diverse traits of different gliomas responsive to same intervention, and especially reflecting the intermediation role of miR-1185-1-3p in U87 under VAMP5 KD plus NDRG4 OE treatment——its originally identified context (fig 1) ——due to similar trend on cell cycle alterations. Xenograft result in fig 6 demonstrates the consistent suppression of tumor growth via disturbing PLK1, either by direct downregulation or interfering its normal distribution (discordance phenotype of Hela_drvt2 between in-vivo and in-vitro implies extra mechanism that will be discussed later). All these results prove a wide-spectrum effectiveness of miR-1185-1-3p inhibition via downregulating PLK1 across gliomas and Helas. Guided by proteomic data from our previously published work, combined with bioinformatic analysis of interactions between miR-1185-1-3p and the 3′UTRs of all protein-coding transcripts, we identified another miR-1185-1-3p target, LGALS8. This oncogene and immune evasion regulator [19–21]is also possible to markedly downregulated in a subset of cell lines upon miR-1185-1-3p inhibition (fig 8). Notably, Hek293T is the standard model cell for luciferase assays, a common experimental approach in microRNA research. However, our experiments expressing the miR-1185-1-3p sponge in Hek293T (fig 15a-c, g) showed sponge-induced upregulation of PLK1 in the absence of obvious 3′UTR mutations, rather than the PLK1 downregulation observed in multiple gliomas and Hela_drvt1 cell lines. This discrepant finding demonstrates that the up-regulatory action of miR-1185-1-3p on its 3′UTR targets can only be meaningfully investigated within the native cellular context. Documenting the responsiveness of 3′UTR targets in matched cellular backgrounds is therefore important for advanced study. Furthermore, sponge sequence OE plus miR-1185-1-3p OE in Hek293T (fig 15) indicates a non-reciprocal pattern of miR-1185-1-3p regulation: MicroRNA inhibition upregulates PLK1, whereas microRNA overexpression fails to downregulate PLK1; MicroRNA overexpression downregulates LGALS8, whereas microRNA inhibition with sponge cannot upregulate LGALS8. These non-reciprocal regulatory features, together with the aforementioned context-dependent trait, strongly indicate that the commonly used luciferase reporter assay is not a reliable tool for investigating the function of miR-1185-1-3p in upregulating its 3′UTR targets, because results obtained from ectopic transfection of microRNA in reporter plasmid-containing Hek293T fail to reflect the regulatory relationships existing within the native context of tumor cells and the real outcome of reversive microRNA inhibition. Accordingly, this assay was not adopted in this study.

Consistent with the context-dependent characteristic reported in previous literatures, the two validated miR-1185-1-3p 3′UTR targets identified in this study, PLK1 and LGALS8, exhibit divergent protein downregulation patterns across different cell lines upon same miR-1185-1-3p inhibition by sponge sequence. PLK1 failed to downregulate in glioma line T98G (fig 3) and most of non-glioma lines (fig 4b); LGALS8 also behaved heterogeneous downregulation response (fig 8c-d). This divergency apparently does not originated from 3′UTR sequence mutation (fig 2d, fig 4d, fig 8g, fig S4. fig 15). We therefore identified a series of context determinants using RNA-seq data of those cell lines that responses of PLK1 or LGALS8 were verified (fig 9) and experimentally validated the regulation role of CHRDL1 and ZNF215 with additional traits discovered (fig 10, fig S2, fig S3). To the best of our knowledge, the above findings regarding the context-dependent determinants CHRDL1 and ZNF215 are reported here for the first time. Theoretically, these observations provide phenotypic clues and reference cases for future mechanistic investigations. We have only validated CHRDL1 and ZNF215, while other candidate genes identified in fig 9b–c and Supplementary files 3–4 also warrant functional validation and in-depth characterization. On the other hand, results exemplified by ZNF215 show that ZNF215 can even reverse the trend of LGALS8 protein changes induced by the miR-1185-1-3p sponge, switching the pro-expression activity of miR-1185-1-3p into suppressive activity. Given the multi-target nature of microRNAs, such reversal is likely to trigger systematic alterations across multiple targets. Whether these global changes can be exploited for cancer therapy merits further exploration. Given that direct manipulation of context-dependent determinants systematically affects multiple microRNA-regulated 3′UTR targets, typically without altering target mRNA abundance (fig 10g), studies adopting this strategy rely on advanced and precise proteomic technology. From a translational perspective, the T98G case (CHRDL1 OE + sponge sequence OE downregulated PLK1 compared to control) demonstrates that appropriate modulation of context-dependent regulators can convert cells that are originally insensitive to the miR-1185-1-3p sponge into responsive cells. This strategy may be further developed, for instance by combining CHRDL1 overexpression, ZNF215 knockout (not limited to these two validated determinants), and miR-1185-1-3p sponge overexpression. Such a combination may simultaneously downregulate PLK1 and LGALS8 in the same cancer cell line, strengthening anti-tumor efficacy by suppressing both cell proliferation and immune evasion. Meanwhile, the A172 case (fig S3b, 4th row), in which combined miR-1185-1-3p sponge and CHRDL1 overexpression abolished the original PLK1 downregulation, underscores that this strategy of enhancing anti-tumor effects by modulating context determinants requires the regulatory factors to match the correct cellular context, which reinforces the importance of documenting responsiveness of individual cases.

Except for the direct effects of the miR-1185-1-3p sponge on its 3′UTR targets, observations from fig 4 — including unaltered PLK1 expression alongside substantial growth suppression in the non-glioma cell lines HepG2 and MDMB231, and the actual growth inhibition of HeLa_drvt2 in the subcutaneous xenograft model without global PLK1 downregulation (despite aberrant PLK1 distribution, shown in fig 6) — indicate that miR-1185-1-3p acts through pathways other than direct PLK1 repression. In addition, it remains possible that these PLK1-independent effects also exist in glioma cell lines where sponge-driven PLK1 downregulation has been validated. So we performed GSEA searching against MsigDB Hallmark collection [64] on RNA-seq data of related gliomas and non-gliomas cell lines to find overall alterations (result shown in fig 7 and fig 11). These enrichment analyses revealed that several gene sets critical for tumor growth, including hypoxia (adaptation)[33, 65, 66], epithelial–mesenchymal transition [67, 68], and glycolysis [69, 70] (the three most frequently enriched sets, ranked by occurrence frequency), were significantly downregulated across both glioma and non-glioma cell lines. Besides these, other less consistent gene sets, such as (cell-cycle related) E2F targets [64]and angiogenesis[71], were significantly downregulated only in specific cell lines; nevertheless, these sets are also functionally important for tumor growth based on biological knowledge. The following protein-level validations with TSA staining assay demonstrated the real downregulation trends of core enrichment genes (Hypoxia set belonging NDRG1, VEGFA, CXCR4, CA9; EMT set included SNAI2, HK1 and SLC2A1 from Glycolysis set and member of E2F target set HMGA1/HMGB2) known as canonical tumor inhibition targets in corresponding cancer type (fig 12, fig 13, fig 14). Most of the genes above are not miR-1185-1-3p’s 3′UTR except SLC2A1 (verified in our supplementary file 5), so their downregulation is not mainly a consequence of miR-1185-1-3p inhibition on its direct 3′UTR targets, but an indirect, cumulative systemic alteration arising from changes in a series of direct targets and their downstream effects. It should be noted that, although PLK1 expression in T98G is not downregulated upon miR-1185-1-3p sponge treatment, enrichment analyses for T98G shown in fig 7a also reveal this systemic downregulation of oncogenic gene sets, including EMT and hypoxia adaptation. This indicates that anti-tumor effects triggered by miR-1185-1-3p inhibition do occur in T98G, yet these effects are difficult to validate directly because T98G is non-tumorigenic in nude mice, and phenotypes such as attenuated hypoxia adaptation generally exert unobvious effects on cell viability at cellular level. Together with the prominent enrichment of downregulated gene sets including hypoxia, EMT, glycolysis, and E2F targets in other glioma cell lines (fig 7a) and the supporting results from non-glioma cell lines (2 Hela derivative lines in fig 7a, HepG2 and MDMB231 results in fig 11a, fig 11d, fig 12–14), these findings suggest that the systemic downregulation of oncogenic gene sets induced by the miR-1185-1-3p sponge represents a more general inhibitory outcome than the direct downregulation of its tumor-supportive 3′UTR targets. The systemic anti-tumor effect of the miR-1185-1-3p sponge requires validation in more cancer cell lines to establish its pan-cancer applicability. Validated lines can be grouped by phenotype (for example, if miRNA sponge suppress tumors, what gene sets responsible for tumor progression/survival are significantly affected). Comparative analysis of intergroup divergent features and consistent signatures among independent cell lines within each group, combined with multiple technical approaches, will facilitate mechanistic exploration of these systemic influences.

The systemic alterations triggered by the sponge sequence warrant particular discussion in HCC827 and SW837. In HCC827, first, the miR-1185-1-3p sponge produced markedly distinct GSEA enrichment profiles under in xenograft model versus in-vitro conditions (Fig 11b, d): the xenograft setting exhibited downregulation of the commonly observed hypoxia and EMT gene sets, together with other unique gene sets shaped by the in vivo tumor microenvironment; these changes were absent in in-vitro samples. This observation supports the notion that tumors experience greater hypoxia-adaptive and EMT pressure in vivo than in cell culture. Second, unlike other cancer cell lines, sponge expression in HCC827 actually promoted tumor growth (fig 11b). Furthermore, VEGFA, a core oncogenic gene within the hypoxia-adaptation signature, showed an upward trend in the matched xenograft samples rather than the downregulation detected by RNA-seq (fig 12, fig S6), consistent with the pro-tumor phenotype. This implies that VEGFA protein may evade degradation or undergo compensatory stabilization in HCC827, causing elevated protein abundance despite reduced transcript levels. A published study supports this possibility, demonstrating that de-ubiquitination-dependent stabilization of VEGFA can drive progression in lung adenocarcinoma cell lines [72].

In SW837, while tumor weight showed no statistically significant difference, miR-1185-1-3p inhibition tended to reduce tumor mass/volume in two separate batches of SW837 xenograft assays (fig 11b-c and fig S5), which is indicative of a recurring pattern. We failed to acquire RNA-seq data of SW837 spheres because xenograft model-derived spheres of this cell line showed low alignment rate to human genome (<20% across 2 batches, while the displayed HCC827 spheres RNA-seq data all showed >70% alignment rate) that were apparently unreliable for analysis. We verified that this phenomenon arises from the unique tumorigenic properties of SW837, rather than artifact caused by the inadvertent excision of matrixgel-containing mouse tissue, because the bulge formed by subcutaneous injection with blank control (matrix gel/ DMEM mix without cells) resolves within 3 days usually, unable to maintain sphere-like structure. Therefore, the cell level SW837 miR-1185-1-3p sponge RNA-seq result was considered (fig 11a). No Hypoxia adaption set was hit. In fact, SW837 looks like a growth promoting outcome based on the GSEA upregulation enrichments of E2F targets set related to cell cycle regulation (the annotation of this “E2F target” label in MsigDb) and Oxidative phosphorylation. However, this rapid growth elevates oxygen demand. Combined with the established feature that the miR-1185-1-3p sponge systematically suppresses the hypoxia adaptation signature across multiple cell lines (fig 7a, fig 11a, 11d), this growth acceleration effect instead exacerbates hypoxic stress in vivo and counteracts the growth promoting roles of E2F target /Oxidative phosphorylation upregulation observed in-vitro, causing mild inhibition of SW837 and real protein-level downregulation of Hypoxia adaptive genes (fig 12). Along this line of thought, the GSEA results of miR-1185-1-3p overexpression in SW837 shown in fig S10 (downregulation of hypoxia signatures and upregulation of the G2M checkpoint indicating enhanced proliferation) suggest that this treatment may also suppress SW837 tumor growth in vivo despite the non-responsive observation on in-vitro viability (fig S8, SW837 result). The potential growth-suppressive effect of miR-1185-1-3p overexpression in rectal adenocarcinoma, together with the reliability and mechanistic basis of tumor suppression by the miR-1185-1-3p sponge, requires validation in additional cell lines of the similar cancer type.

Finally, the results in fig 15 demonstrate that the Hek293T-based luciferase reporter assay is unreliable for investigating the up-regulatory effects of miR-1185-1-3p, owing to context-dependent and non-reciprocal regulatory features. We therefore overexpressed miR-1185-1-3p in the in-situ context of cell lines in which the miR-1185-1-3p sponge had been validated to downregulate the 3′UTR targets PLK1 or LGALS8, aiming to directly verify the up-regulatory activity of this microRNA as well as its impacts on cellular viability and global transcriptional responses. However, most of the results are negative. With reliable microRNAs overexpression confirmed (fig S8b), only a small subset of these cell lines exhibited the expected significant increase in cell viability (fig S8a). Notably, the results in fig S9 showed that miR-1185-1-3p overexpression in the endogenous context failed to upregulate PLK1 or LGALS8 in any of the tested cell lines. Furthermore, GSEA profiles obtained upon endogenous miR-1185-1-3p overexpression (fig S10) were highly heterogeneous and apparently did not represent a simple reverse signature of the GSEA signatures observed under miR-1185-1-3p sponge conditions. These findings strongly support the non-reciprocal regulatory behavior of miR-1185-1-3p within its endogenous cellular context. Its pro-expression effect on 3′UTR targets operates only within a defined range of abundance; Ectopic overexpression fails to directly upregulate the expression of these 3′UTR targets and cannot recapitulate the systemic RNA level changes in the opposite direction of microRNA sponge results. Therefore, direct validation of the microRNA’s up-regulatory function remains absent in the present study. We noted a subtle observation: the 3′UTR of PLK1 in HepG2 and MDMB231 harbors a high proportion of A-to-G base mutation (fig 4g). Consistent with this, IF staining revealed that these two cell lines exhibited lower basal PLK1 levels compared with other non-glioma cell lines and the glioma cell lines shown in fig 2–3; moreover, PLK1 expression did not change markedly upon miR-1185-1-3p sponge treatment. miRanda predictions further indicated that miR-1185-1-3p cannot bind this A-to-G-mutated 3′UTR sequence (data not shown). This observation inspires a future experimental strategy: CRISPR-dCas9 based base editing, which enables precise DNA base substitution without generating double-strand breaks [73, 74] and have been developed recognizing wider range of PAM (Protospacer Adjacent Motif) [75–77], can be used to disrupt native miRNA–3′UTR interactions while not altering miRNA expression level largely. This approach may circumvent the constraints of non-reciprocal regulation and permit direct validation of the miRNA-mediated upregulation of PLK1, LGALS8 and other putative 3′UTR targets.

## Conclusion

This study demonstrates that the miR-1185-1-3p sponge acts as a broad anti-tumor strategy by directly repressing its 3′UTR targets PLK1 and LGALS8 to suppress tumor growth or immune-evasion, providing indirect evidence for the microRNA’s up-regulatory activity. The downregulation of these targets upon miR-1185-1-3p inhibition is context-dependent, independent of 3′UTR mutations, and controlled by multiple context determinants. We validated two such regulators: CHRDL1 potentiates sponge-induced PLK1 downregulation, whereas ZNF215 attenuates sponge-induced LGALS8 downregulation and even reverse alteration trend by converting LGALS8 to upregulation under miR-1185-1-3p sponge. Potential crosstalk exists between these two factors, and their functions are also context-restricted, requiring a correct cellular background. Beyond direct 3′UTR targeting, miR-1185-1-3p triggers systemic anti-tumor signatures in glioma and non-glioma lines, including reduced RNA or protein expression of gene sets for hypoxia adaptation, EMT, glycolysis and cell-cycle-related E2F targets. A notable exception is lung adenocarcinoma, where the sponge promotes tumor growth; In this case, the oncogene VEGFA showed discordant upregulation, indicating a resistance and escape to protein degradation despite reduced transcripts. Finally, we confirmed the non-reciprocal pattern of miR-1185-1-3p regulation: in-situ overexpression of miR-1185-1-3p is unable to upregulate 3′UTR targets PLK1 and LGALS8 that are confirmed downregulated under miR-1185-1-3p sponge. Together, these results support the utility of the miR-1185-1-3p sponge as a broad anti-tumor strategy for most tested glioma and non-glioma cell lines (but not lung adenocarcinoma), refine our understanding of miR-1185-1-3p functions, and offer valuable clues for future study.

## Supporting information

Supplementary materials including figures tables and files

## Acknowledgement

None

## Author Contributions

Yinghao Zhang: Conceptualization, data curation, investigation, visualization, writing original draft, funding acquisition; Jinhai Wang: Investigation, visualization; Hua Yang: investigation and methodology; Xuhong Lin: Review and editing, funding acquisition; Changjiang Qin: Funding acquisition; Pengpai Zhang: Review and editing.

## Ethics approval

All animal experiments were performed in accordance with the ARRIVE guidelines and were approved by the Medical Ethics and Experimental Animal Welfare Committee at Henan University School of Medicine (Reference No.: HUSOM2025-1015).

## AI tool statement

This manuscript utilized large language model (LLM)-based artificial intelligence (ChatGPT and Doubao) tools for English language polishing. All AI-generated content has been reviewed and validated by the authors, who take full responsibility for the scientific validity of all research content and results presented in this paper.

