## Supplementary materials including figures tables and files for "Context-dependent and non-reciprocal responses of miR-1185-1-3p to its predicted targets accompanied by broad transcriptional alterations across gliomas and non-glioma cancer models": Supplemental figures.pdf

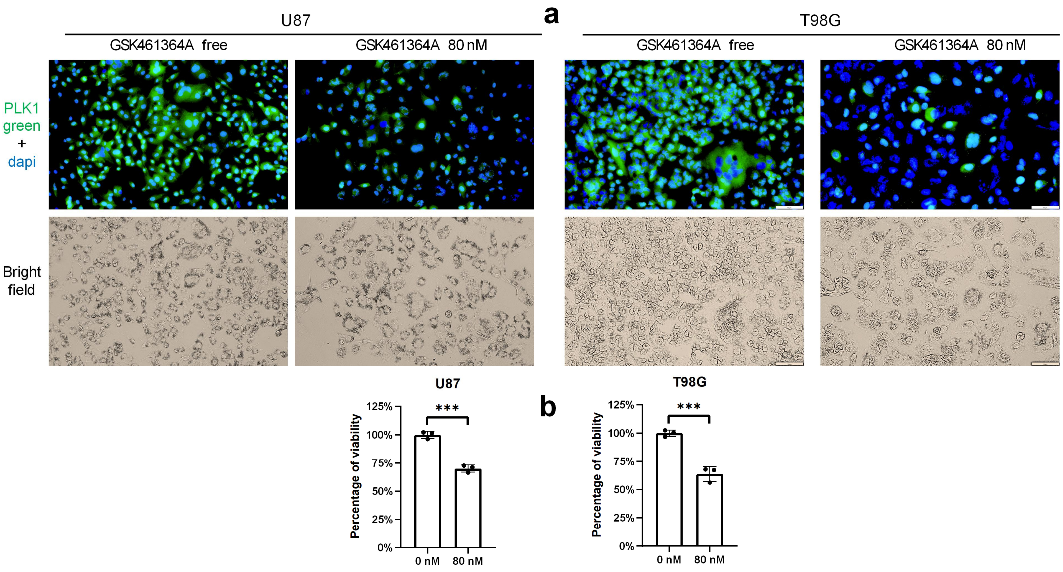



**Fig S1: Expression of PLK1 is proved vital for tumor growth and survival via treatment of PLK1 inhibitor/degrader GSK461364A;** a: IF staining PLK1 results on U87 and T98G under GSK461364A treatment; b: cell viability test

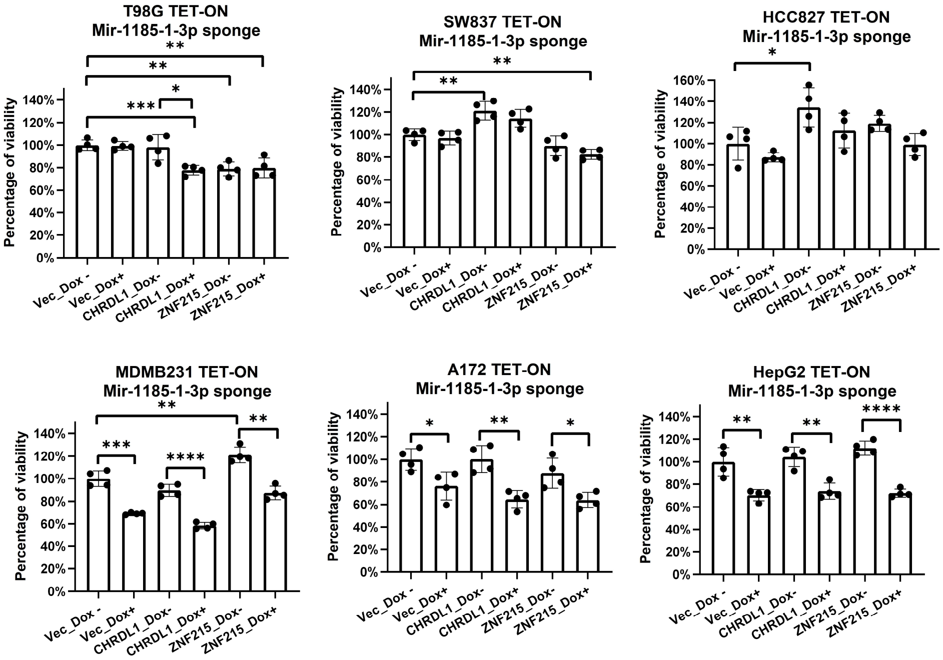



**Fig S2: CCK8 results of all related 6 tumor cell lines under inducible miR-1185-1-3p sponge sequence OE combining CHRDL1 or ZNF215 OE**

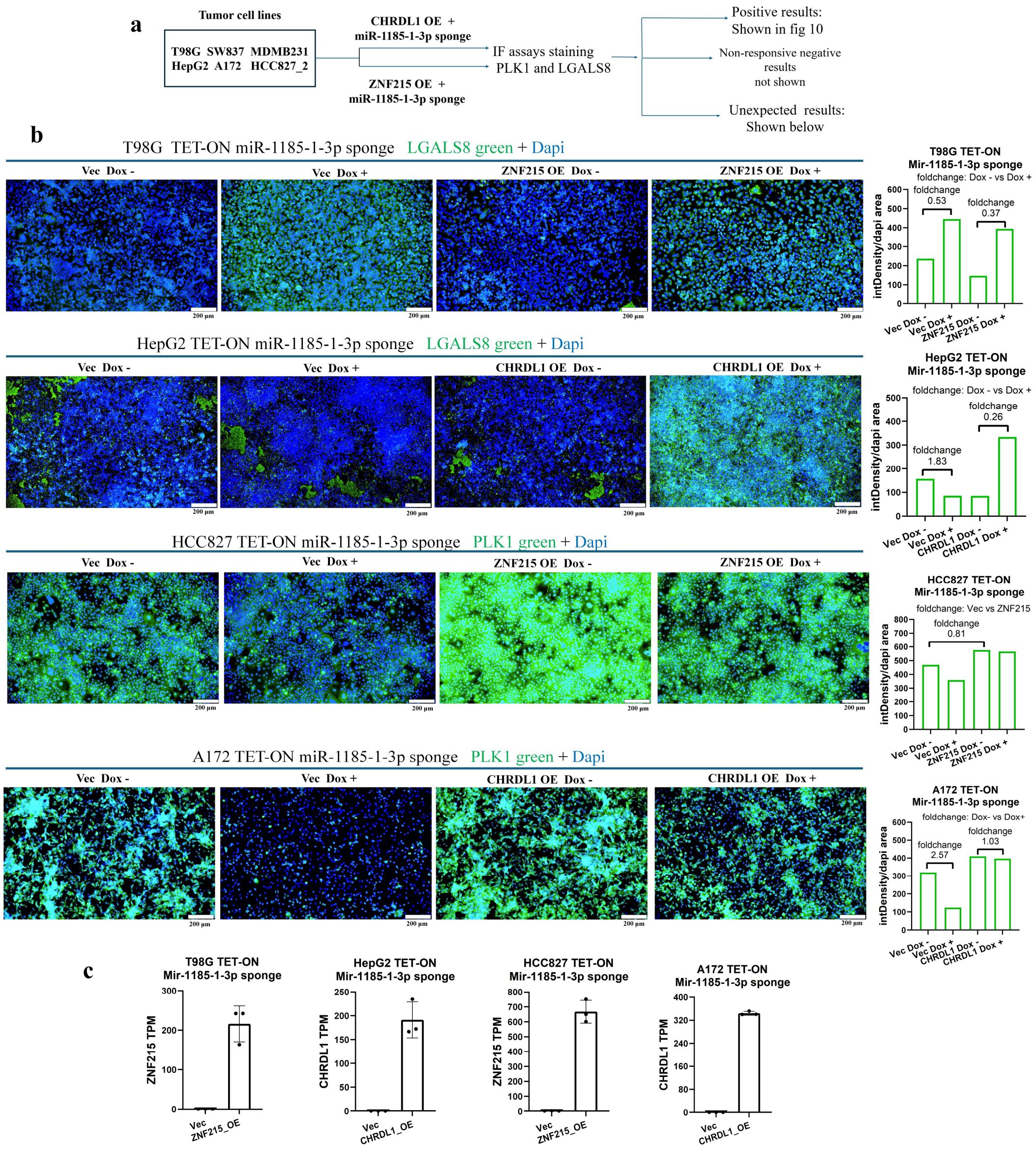



**Fig S3: Unexpected results of IF assays staining 3’UTR targets of miR-1185-1-3p, PLK1 and LGALS8 on above cell lines in Fig S2 with inducible sponge sequence OE combining CHRDL1 OE or inducible sponge sequence OE plus ZNF215 OE conditions;** a: Overall design and exhibition strategy; b: IF results combining semi-quantification of the whole-image display of the unexpected results; c: RNA-seq results demonstrating the overexpressing of ZNF215 or CHRDL1 in corresponding cell lines

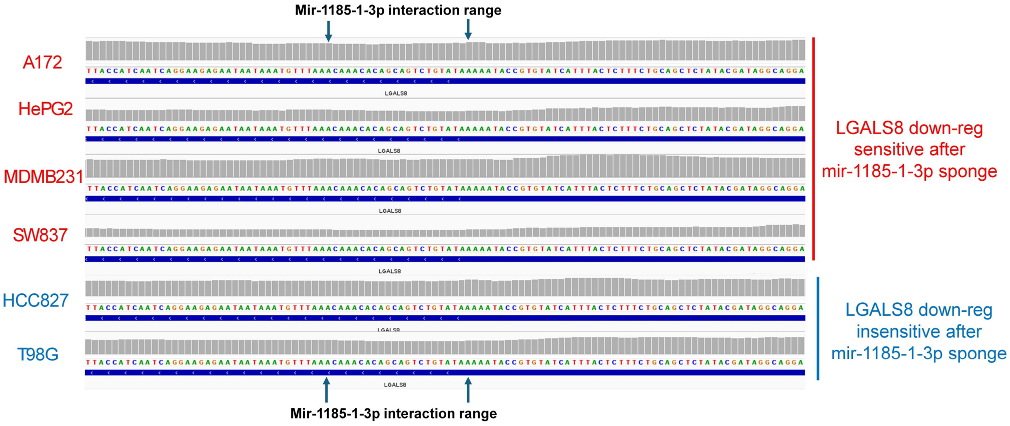


**Fig S4: RNA sequence coverage of LGALS8 3UTR range interacting with miR-1185-1-3p in additional cell lines indicating the distinct response of LGALS8 to miR-1185-1-3p sponge is non-relevant to sequence variation**

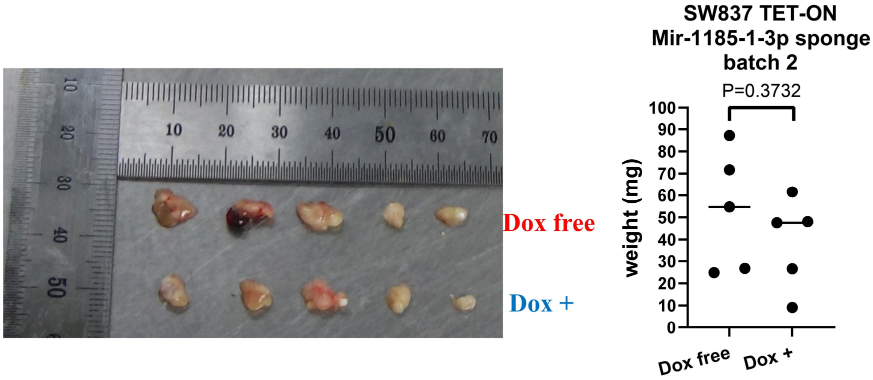


**Fig S5: Tumor spheres size and weights exhibition of another batch of SW837 TET-ON sponge assay in subcutaneous xenograft model indicating a reproducible suppression trend of SW837 growth, although not significant.**

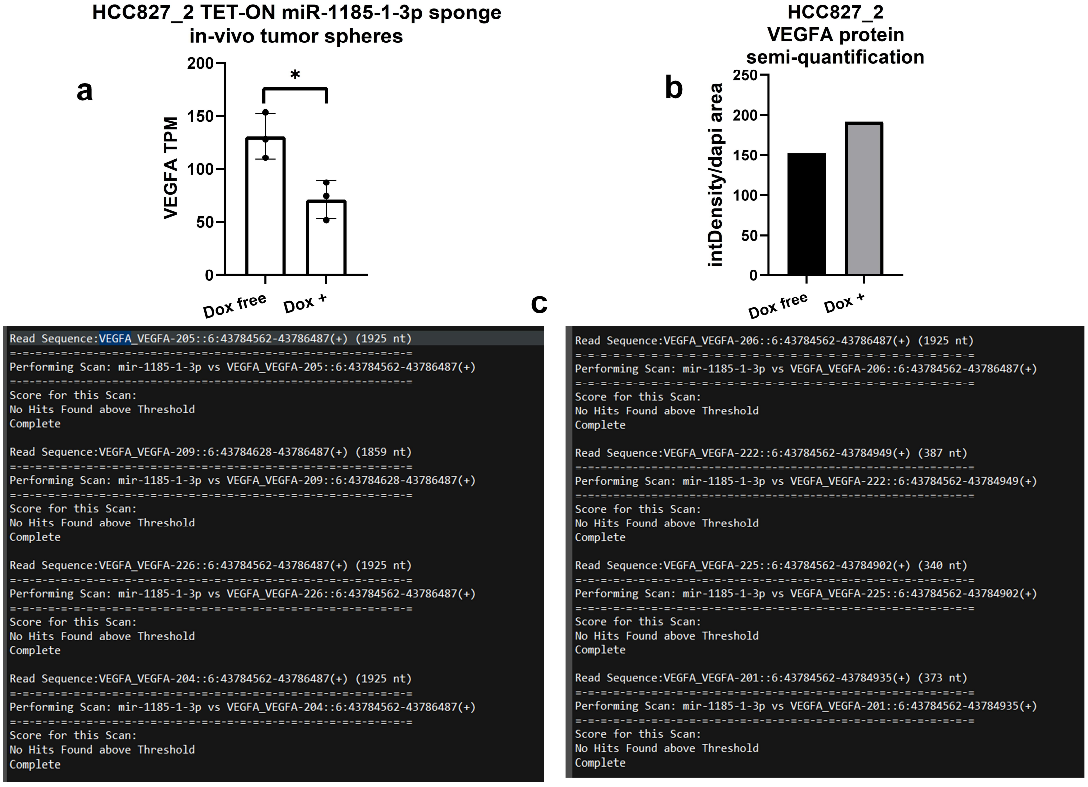



**Fig S6: In HCC827 xenograft tumors with miR-1185-1-3p sponge expression, the oncogenic VEGFA protein showed resistance to degradation; VEGFA protein was increased, showing an opposite trend to its downregulated mRNA in tumor spheres of the same batch, and VEGFA is not a 3’UTR target of miR-1185-1-3p;** a: VEGFA TPM expression from bulk RNA-seq of tumor sphere samples, shown as fig 11b of HCC827 result; b: Protein level semi-quantification of HCC827 whole-sight IF images staining VEGFA shown as fig 12; c: miRNA/3’UTR interaction analysis result between miR-1185-1-3p and all the 3’UTR of all VEGFA protein-coding transcripts (annotated by Ensemble human genome annotation version 108), indicating VEGFA-related alterations is not due to direct single-target regulation of miR-1185-1-3p.

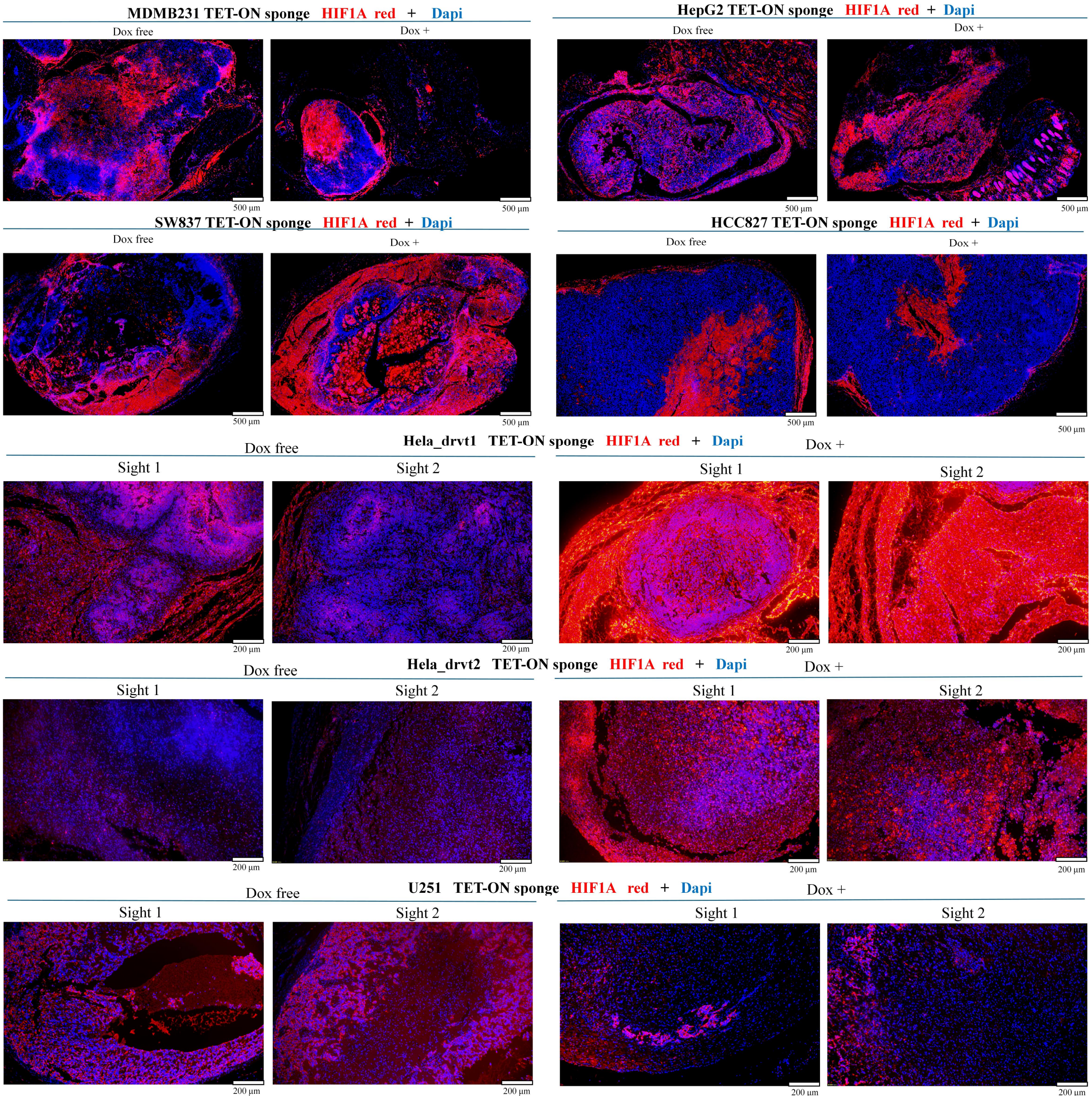


**Fig S7: TSA-mediated HIF1A staining was used to assess HIF1A expression in seven cell lines where hypoxia-adaptive genes showed downregulation on the mRNA or protein level. miR-1185-1-3p sponge does not consistently down-regulate HIF1A expression as expected, upregulation, downregulation and overall non-responsive of abundance are all possible.**

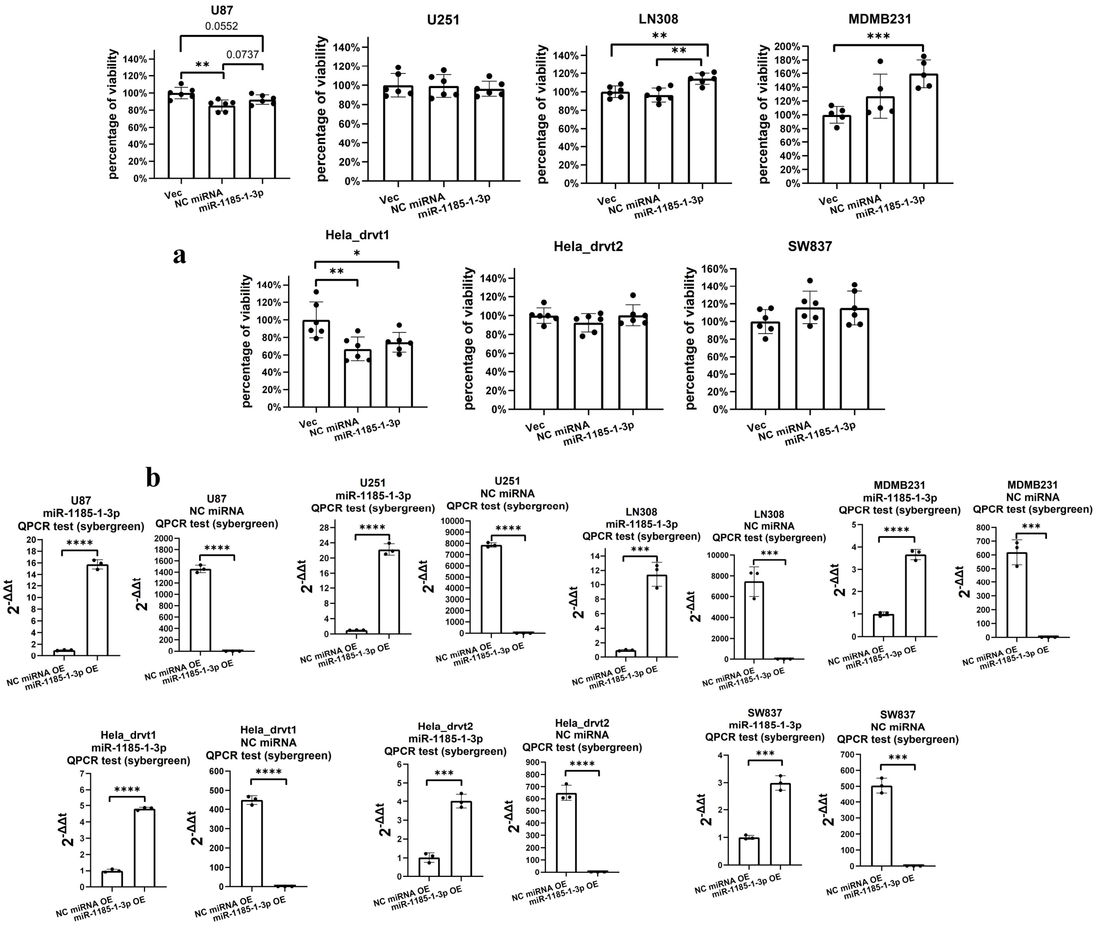



**Fig S8: QPCR or CCK8 results of tumor cell lines overexpressing miR-1185-1-3p or NC (negative control) microRNA;** a: CCK8 results; b: microRNA QPCR results testing NC miRNA and miR-1185-1-3p (using stem-loop method), respectively

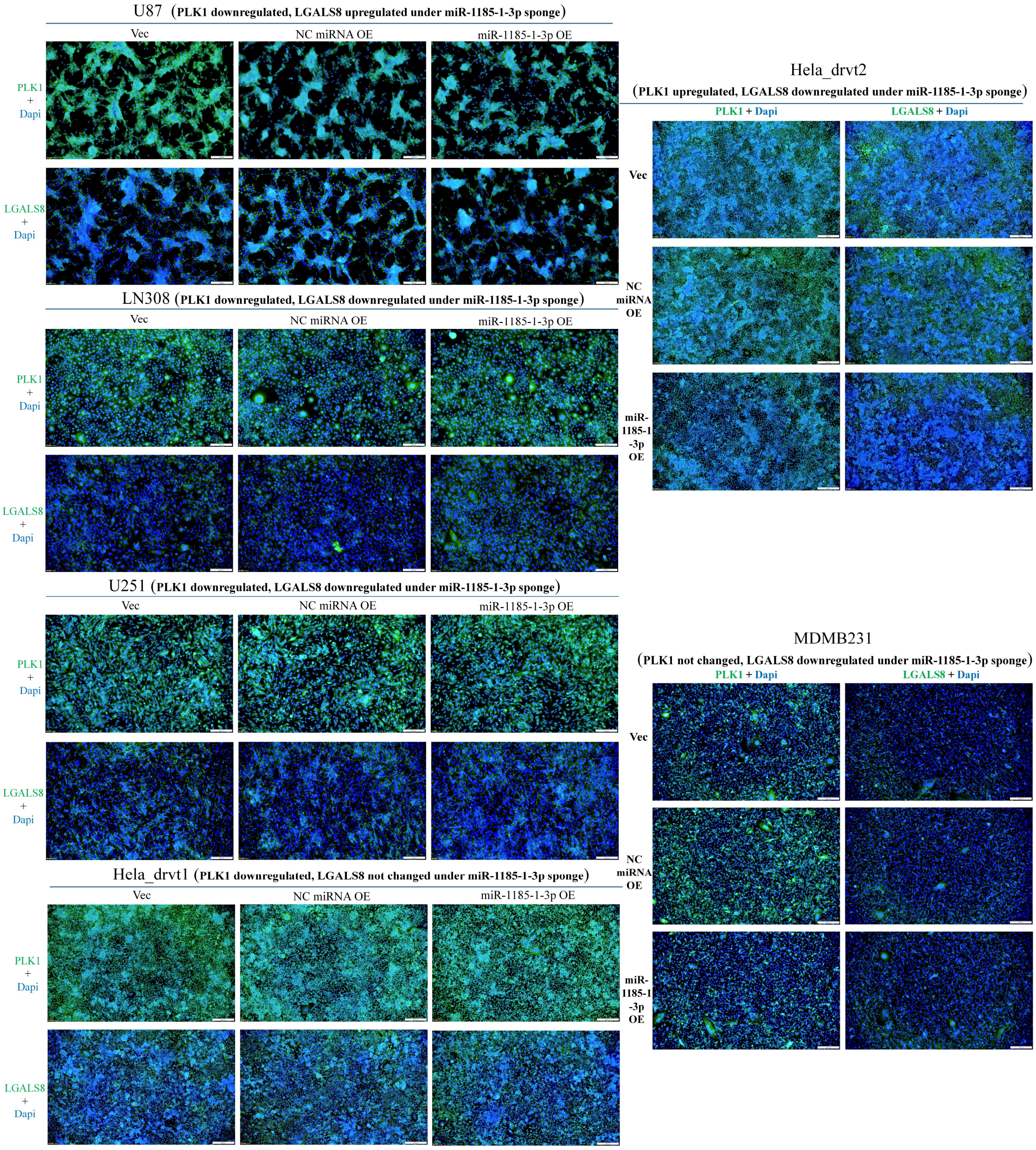


**Fig S9: A negative result: IF assay results staining PLK1 and LGALS8 in 6 tumor cell lines (that these 2 targets are downregulated under miR-1185-1-3p sponge sequence expression) overexpressing miR-1185-1-3p or NC miRNA, indicating the non-reciprocal regulation form of miR-1185-1-3p: its overexpression failed to apparently upregulate PLK1 or LGALS8;** Scales stand for 200μm

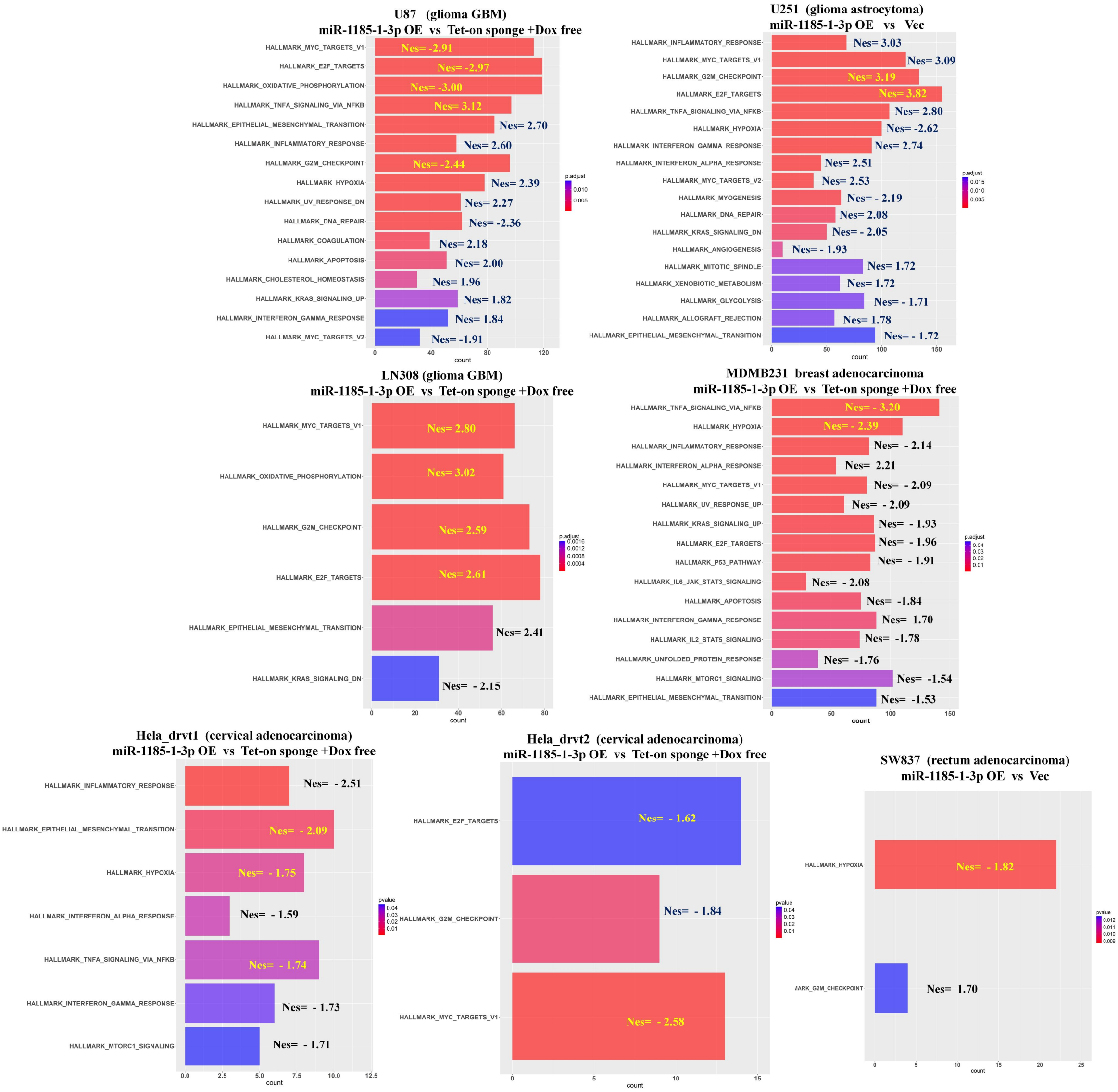


**Fig S10: GSEA barplot results of 7 tumor cell lines overexpressing miR-1185-1-3p, indicating the non-reciprocal regulation pattern of this microRNA on cumulative, systematic RNA-level alterations compared to the previous miR-1185-1-3p inhibition results in fig 7 and fig 11**
