## Supplementary materials including figures tables and files for "Context-dependent and non-reciprocal responses of miR-1185-1-3p to its predicted targets accompanied by broad transcriptional alterations across gliomas and non-glioma cancer models": Supplementary table.pdf

TableS1: Lentiviral based overexpressing sequences detail; Blue regions stand for 4-mers repeating unit of sponge sequence directly binding miR-1185-1-3p; Red regions are mature sequences of miR-1185-1-3p or NC (Negative Control) miRNA, green regions are reverse-complementary of mature microRNAs sequence lacking $9^{th}$ and $10^{th}$ bases

| Lentivirus function | Sequence (5’ to 3’ sense strand) cloned into vector plasmid |
| --- | --- |
| miR-1185-1-3p inhibition by sponge sequence expression (stable or inducible) | ATAAGAGTCGGGCCTGTATATtatacATAAGAGTCGGGCCTGTA<br>TATacatcATAAGAGTCGGGCCTGTATATtcttcaATAAGAGTCGG<br>GCCTGTATAT |
| miR-1185-1-3p overexpression (stable) | GATCCGATATACAGGGGGAGACTCTTATTTCAAGAGAAT<br>AAGAGTCCCCCTGTATATTTTTTG |
| NC miRNA overexpression (stable) | GATCCGTTTGTACTACACAAAAGTACTGTTCAAGAGACA<br>GTACTTGTGTAGTACAAATTTTTTG |
| CHRDL1 overexpression (stable) | ATGAGAAAAAAGTGGAAAATGGGAGGCATGAAATACAT<br>CTTTTCGTTGTTGTTCTTTCTTTTGCTAGAAGGAGGCAAA<br>ACAGAGCAAGTAAAACATTCAGAGACATATTGCATGTTT<br>CAAGACAAGAAGTACAGAGTGGGTGAGAGATGGCATCC<br>TTACCTGGAACCTTATGGGTTGGTTTACTGCGTGAACTG<br>CATCTGCTCAGAGAATGGGAATGTGCTTTGCAGCCGAGT<br>CAGATGTCCAAATGTTCATTGCCTTTCTCCTGTGCATATT<br>CCTCATCTGTGCTGCCCTCGCTGCCCAGAAGACTCCTTA<br>CCCCCAGTGAACAATAAGGTGACCAGCAAGTCTTGCGA<br>GTACAATGGGACAACTTACCAACATGGAGAGCTGTTCGT<br>AGCTGAAGGGCTCTTTCAGAATCGGCAACCCAATCAATG<br>CACCCAGTGCAGCTGTTCGGAGGGAAACGTGTATTGTG<br>GTCTCAAGACTTGCCCCAAATTAACCTGTGCCTTCCCAG<br>TCTCTGTTCCAGATTCCTGCTGCCGGGTATGCAGAGGAG<br>ATGGAGAACTGTCATGGGAACATTCTGATGGTGATATCTT<br>CCGGCAACCTGCCAACAGAGAAGCAAGACATTCTTACC<br>ACCGCTCTCACTATGATCCTCCACCAAGCCGACAGGCTG<br>GAGGTCTGTCCCGCTTTCCTGGGGCCAGAAGTCACCGG<br>GGAGCTCTTATGGATTCCCAGCAAGCATCAGGAACCATT<br>GTGCAAATTGTCATCAATAACAAACACAAGCATGGACAA<br>GTGTGTGTTTCCAATGGAAAGACCTATTCTCATGGCGAG<br>TCCTGGCACCCAAACCTCCGGGCATTTGGCATTGTGGAG<br>TGTGTGCTATGTACTTGTAATGTCACCAAGCAAGAGTGT<br>AAGAAAATCCACTGCCCCAATCGATACCCCTGCAAGTAT<br>CCTCAAAAAATAGACGGAAAATGCTGCAAGGTGTGTCC<br>AGGTAAAAAAGCAAAAGAAGAACTTCCAGGCCAAAGC<br>TTTGACAATAAAGGCTACTTCTGCGGGGAAGAAACGATG |

| | |
|---|---|
| | CCTGTGTATGAGTCTGTATTCATGGAGGATGGGGAGACA<br>ACCAGAAAAATAGCACTGGAGACTGAGAGACCACCTCA<br>GGTAGAGGTCCACGTTTGGACTATTCGAAAGGGCATTCT<br>CCAGCACTTCCATATTGAGAAGATCTCCAAGAGGATGTT<br>TGAGGAGCTTCCTCACTTCAAGCTGGTGACCAGAACAA<br>CCCTGAGCCAGTGGAAGATCTTCACCGAAGGAGAAGCT<br>CAGATCAGCCAGATGTGTTCAAGTCGTGTATGCAGAACA<br>GAGCTTGAAGATTTAGTCAAGGTTTTGTACCTGGAGAGA<br>TCTGAAAAGGGCCACTGTTAG |
| ZNF215 overexpression<br>(stable) | ATGCAGCCTCTGAGCAAGTTGATGGCTATCTCAAAACCT<br>CGAAACCTGTCTCTACGTGAACAAAGAGAGGTTCTGAG<br>AGCAGATATGTCTTGGCAGCAGGAAACCAACCCCGTCGT<br>GGAGACACATGACTCTGAGGCATCTCGTCAAAAGTTCA<br>GACATTTCCAGTATTTGAAAGTGTCTGGGCCCCATGAAG<br>CCCTGAGCCAACTCTGGGAGCTCTGTCTTCAATGGCTGA<br>GACCAGAGATTCATACAAAGAAGCAGATTATAGAACTGT<br>TGGTGCTGGAACAATTCCTGGCAATCCTGCCTGAAGAAG<br>TCAGGACTTGGGTGAATTTACAACATCCAAACAACAGTA<br>AAGATATGGTGACCCTCATAGAAGATGTGATTGAAATGC<br>TTGAAGATGAAGATATGCCCTGCAAGGACTCTGCCCTGC<br>AGATGGGGAGCATCAAGGAGAAAATGAAAGCTGGCTCA<br>CGAACAGGCAAACCACAGGAACCAGTGACATTCAAAGA<br>TGTGGTTGTGGAATTCAGCAAGGAAGAGTGGGGGCAAC<br>TGGACTCTGCTGTAAAGAACCTGTACAGGAATGTGATGC<br>TGGAAAACTTTAGGAACCTGAATTCATTGCGTAAAGCAC<br>ATCTACTTTCCAAACCATTTGAGAGCCTTAAGTTGGAGA<br>GTAAGAAAAAAAGATGGATAATGGAGAAAGAAATACCA<br>AGGAAGACTATTTTTGACATGAAGAGTATTTCTGGAGAA<br>GAATCATCCCATGGAGTGATTATGACAAGGCTTACCGAA<br>AGTGGACACCCTTCTTCAGATGCCTGGAAAGGTGAGAAT<br>TGGTTATATAGGAACCAGAAAAAATGGGACATAAATTTG<br>CCACAAGAGGCTTTCATTCCTGAGACAATTTACACTGAG<br>GAGGAAGATTTTGAATGTAGTGAAAATAAGAAAAGCTTT<br>GATATTAATTCAGTTAGCTCAATTTGTGCTATACAAGTGG<br>GAATTCCTTCAAGAAAGGGGTCTCCAAAATGTGATAAGT<br>TTAAAACTTACTTCAAATTTAATTTAGACTCAGTAGGTAA<br>GCAACATTCAGAATATGAATATGGGAATGACTTGAGTTTG<br>AGTACAGATATTCGACACCAAAAAAGTCATACTACAATG<br>AATTCCTATGAATGTTATCAATGTGGGAAAGCCTTCTGCC<br>GAAGTTCATCCCTTATTCGACATCAGATCATTCACACAGG<br>AGAGAAACCCTATAAATGCAGTGAATGTGGGAGATTCTT<br>CAACCGACGTACAAACCTTACTAAGCATCAAAAACTTCA<br>TGCTGAAGCAAAGGCCTGCACAAGCAATAAATGTGGAA |

| | |
| --- | --- |
| | AGGCCTTCAGTAAAAGTGAAGACAGTAATAATCCAACAC<br>TCCATTTTGGAAACAATTTCTATCAATGTGTTAACTGTGG<br>AAAATCCTTCAACCGGAGCTCCTCTCTTATTCGACACCA<br>AATGATTCACACGGGAGAGAAACCATTCAAATGTAAGG<br>AATGTAGTAAAGCCTTCAACAGGAGTTCAAACCTTGTTA<br>AACATCAAAAACTGCATACTCGAGATAAGTCCTGA |
